# Molecular Architecture and Pleomorphism of Intact Measles Virus Particles

**DOI:** 10.64898/2026.12.12.773584

**Authors:** Susmita Khanal, Nathan Hardenbrook, Lauren Gansereit, Andrea Reutzel, Ella Wiggenhorn, William Wan

**Affiliations:** Department of Biochemistry and Center for Structural Biology, Vanderbilt University, Nashville TN, USA

## Abstract

Measles virus is one of the most contagious viruses known, where a single infected individual can transmit the virus to up to 18 susceptible contacts. While measles is vaccine preventable, it remains a major public health concern in regions without vaccine access, and has become a reemerging pathogen in nations where it was previously eradicated. Here, we use cryo-electron tomography to study the molecular architecture of intact, fully-budded measles virus particles. We find that most virions package multiple nucleocapsids (NCs), the ribonucleoprotein complex that contains the viral genome, and that most NCs are too short to package full genomes. The NC can consists of loose coils or coated rigid helices; we determined subnanometer resolution structures of loose and coated NCs as well as the NC coat. We find notable differences in the helical symmetry of *in virio* NCs versus purified, trypsizined NCs, and show that the NC coat is composed of the matrix protein M in a lipid-free Apo state. This is a distinct assembly from the lipid-bound paracrystalline lattice configuration expected in the assembled matrix layer. We also find that our fully-budded particles do not contain an ordered matrix layer and that the glycoprotein layer takes on a highly-packed hexagonal arrangement. Together, our results provide new insights into the assembly and pleomorphism of measles virus.

## Introduction

Measles virus is the most infectious virus known, with a basic reproduction number (R_0_), i.e. how many susceptible individuals an infected person will infect, most often stated as between 12 – 18^1^, though this can be variable in different regions^2^. Measles spreads between individuals via respiratory droplets, where viral particles enter a new host via the respiratory tract^3,4^. There, measles first infects SLAM-positive (signaling lymphocyte activation molecule) immune cells^5^. This initiates a systemic infection, which eventually results in the infection of lung epithelial cells and the release of viral particles into the respiratory tract to spread infection to other individuals.

The most visible symptoms of measles infection include the formation of Koplik’s spots, white lesions on the inside of the mouth, followed by a maculopapular rash that starts at the head and spreads to the rest of the body^3,4^. Other common symptoms include cough, coryza, conjunctivitis, fever, and diarrhea. In most cases, recovery begins after the rash fades, though measles can also produce a variety of other complications. These include pneumonia, acute encephalitis, and severe dehydration, each of which can lead to death, as well as blindness, deafness, and immune amnesia. Persistent infection at a young age can also cause conditions such as subacute sclerosing panencephalitis (SSPE), which causes death 7 – 10 years after initial recovery^6^. While highly effective vaccines available^7^, there are no approved antiviral treatments for measles. In developing nations with poor access to vaccination, measles remains a key driver of childhood mortality. Declining vaccination rates have also led to the resurgence of measles in developed nations, resulting in the recent loss of eradiation status in nations such as the United Kingdom^8^, Spain^9^, Canada^10^, and the United States^11^. As such, it is becoming increasingly important to gain new insights into the basic mechanisms of measles virus infection, including the assembly and structure of its viral particles.

Measles is a member of the mononegavirales order of viruses^12^, which are defined by their single-stranded negative-sense RNA genomes. Mononegaviruses includes many viruses important to human health, including Ebola virus, respiratory syncytial virus (RSV), and rabies virus. Measles is also within the Paramyxoviridae family, which include viruses such as mumps virus, human parainfluenza virus 1, and Nipah virus. Paramyxovirus genomes typically have 6 open reading frames that encode 8 proteins. N is the nucleoprotein, which encapsidates the RNA genome into a helical ribonucleoprotein complex called a nucleocapsid (NC). L is the RNA-dependent RNA polymerase (RdRp), while P is an essential transcription cofactor. M is the matrix protein, which is thought to form assemblies that curve the host plasma membrane to bud viral particles from the host plasma membrane. Paramyxoviruses encode two surface glycoproteins: F, the viral fusion protein; and H, the hemagglutinin protein that binds host cell receptors (called G or HN in some paramyxoviruses). Interactions between F and H facilitate membrane fusion at the host-cell surface, thereby releasing the viral transcription machinery into the host cell cytosol to initiate viral infection.

High-resolution structural studies of measles virus have generally been limited to purified subunits, including NCs isolated from virus^13^ and recombinantly expressed F^14,15^, G^16,17^, and M^18^ proteins. Cryo-electron tomography (cryo-ET) enables 3D visualization of intact viral particles, making it well-suited to characterizing pleomorphic viruses, while subtomogram averaging^19^ (STA) can be used to determine the structure of repeating units. Prior cryo-ET of purified measles virus^20^ has shown that packaged NCs have two morphologies: a loose coiled form and a condensed coated form. This coat is assembled into a 5-start helical configuration that is uncoordinated with the underlying N-helix. Immunosorbent EM suggested that the NC coat consists of M, and no ordered envelope-associated matrix layer was observed. Cryo-ET of measles virus budding from cells^21^ showed a 2D paracrystalline matrix layer and found that F proteins aligned into a related 2D array. Similar 2D arrays have been shown in the Newcastle disease virus (NDV)^22^ and in Nipah virus-like particles (VLPs)^23^ generated by co-expression of M and F.

In this manuscript, we use cryo-ET to characterize the molecular architecture of fully-budded measles virus particles. Using STA, we determine the structure of loose and coated NC, as well as the NC coat, to subnanometer resolutions, providing insights into the assembly of the NC helix and allowing us to definitively show that the coat is formed by M in a lipid-free Apo state^18^. We find high variability in the amount of M coating on individual NCs as well as in the length and number of packaged NCs. We also performed structural analysis of the glycoprotein layer, showing that they pack into a roughly hexagonal paracrystalline array. Taken together, our work provides the highest resolution look at any intact paramyxovirus to date and provides novel insights into molecular mechanisms of measles assembly.

## Results

### Measles forms highly pleomorphic virions

While some mononegavirales families form viral particles with characteristic morphologies, such as the filamentous Filoviridae^24^ or bullet-shaped Rhabdoviridae^25^, the morphologies of paramyxoviruses are highly pleomorphic. Measles particles include roughly spherical, oblate, or elongated morphologies with variable dimensions (Fig 1, S1). We observe that the lumenal density within viral particles can be variable, with some showing dense lumens, patchy dense phases, or virtually transparent lumens (Fig 1, S1). Such patches appear to be attached to NCs and are persistent even in disrupted particles (Fig S2). As previously observed, NCs have two morphologies along their lengths: loosely coiled regions and rigid coated regions (Fig 1, S1). The surface of the particles are completely coated with glycoproteins attached to the outside of the viral envelope. In our dataset, we observe no ordered matrix layer on the inner leaflet of the viral envelope.

**Figure 1:**
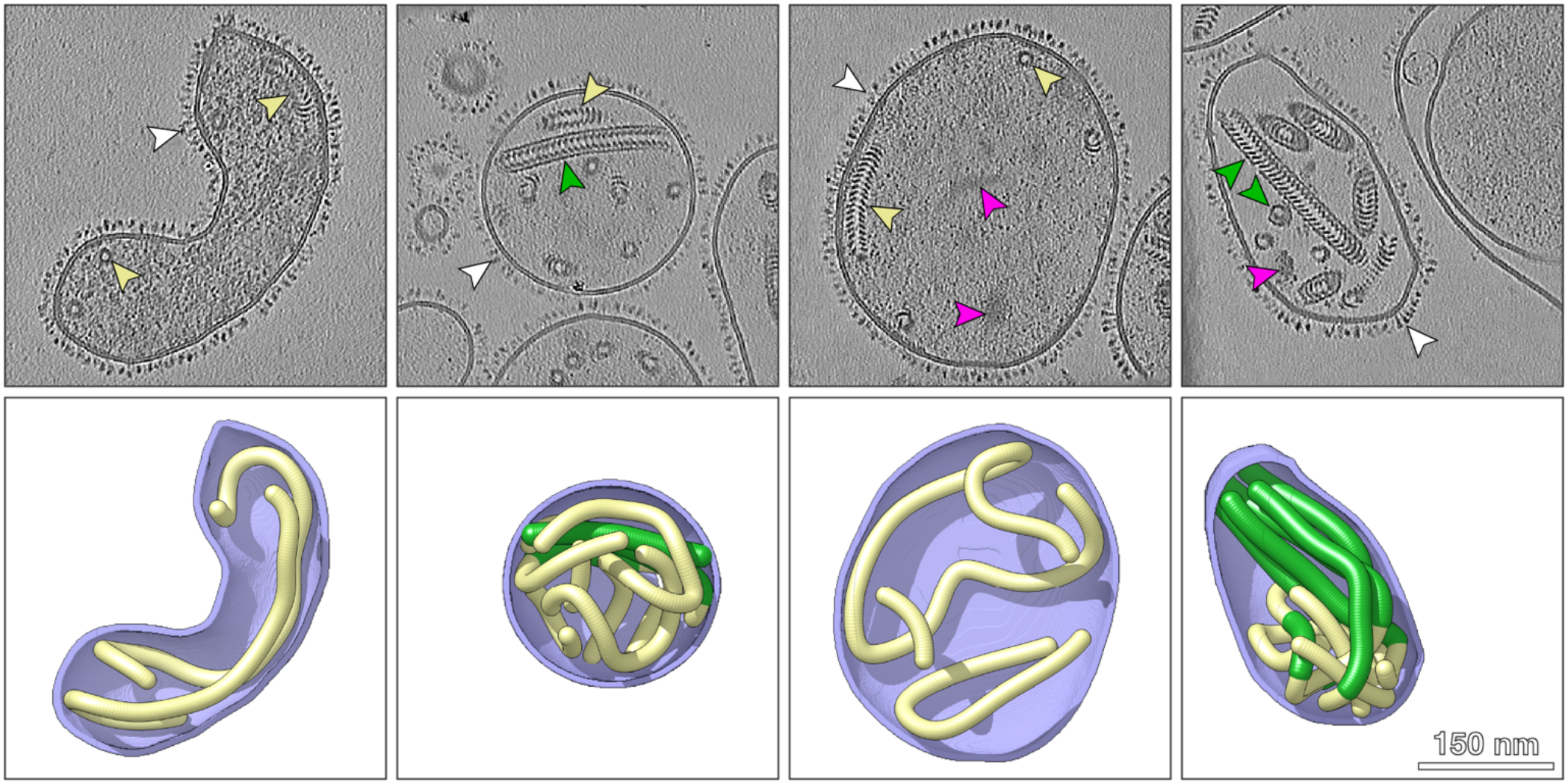
Pleomorphism of Meales Virions. Top row: tomographic slices through the centers of measles virions, showing the pleomorphism in size, shape, and luminal density. White arrowheads indicate glycoprotein layer, yellow indicate loose NCs, green indicates coated NCs, and magenta indicates dense phases within viral lumens. Bottom row: segmentations of membrane envelope (purple) and loose and coated NCs (yellow and green, respectively); top of membrane segmentations are cut to show inner contents.

### Nucleocapsid packaging is highly variable

To better visualize the NCs, we segmented and traced each NC for every intact and complete viral particle in our dataset, annotating loose and coated regions (Fig 1, S1). NC packing appears uncorrelated with particle size, as some particles have tightly packed NCs with nearly no void areas while others are loosely packed with substantial portions of the volume without NC (Fig 1, S1, S3 A,B). We find that for each continuous NC, the amount of coat is variable, with ∼34% of NCs having no coat and ∼15% nearly fully coated (Fig S3C). To estimate the lengths of encapsidated genomes, we combined our measured segmented lengths and average helical parameters determined by STA (see below). The genome length of the measles Edmonston strain we used is15,894 nucleotides, and with 6 nucleotides encapsidated per N and an average subunit rise of 0.5388 nm/subunit (see below), a length of an enscapsiated full genome is expected to be ∼1427 nm. Assuming an error of ±15% due to inaccuracies in segmentation, we find that only ∼11% of packaged NCs are long enough to contain a full genome (Fig S3D), suggesting that most NCs are encapsidating truncated defective viral genomes (DVGs)^24,25^. While the number packaged full genomes is low, most particles package more than one NC; ∼34% of particles package a full genome.

### Structure and Organization of the Nucleocapsid Cores

NCs are ribonucleoprotein complexes whose sole protein component is N. N contains an N- and C-terminal globular domain (NTD and CTD, respectively), separated by a positively charged cleft that binds the single-stranded RNA genome (Fig 2A)^13^. Oligomerization of N is facilitated by N- and C-terminal arms (NTD Arm: residues 1 – 35; and CTD Arm: 373 – 390), which bind into adjacent N subunits along the NC helix. N also has a C-terminal disordered tail (residues 391 – 525).

**Figure 2:**
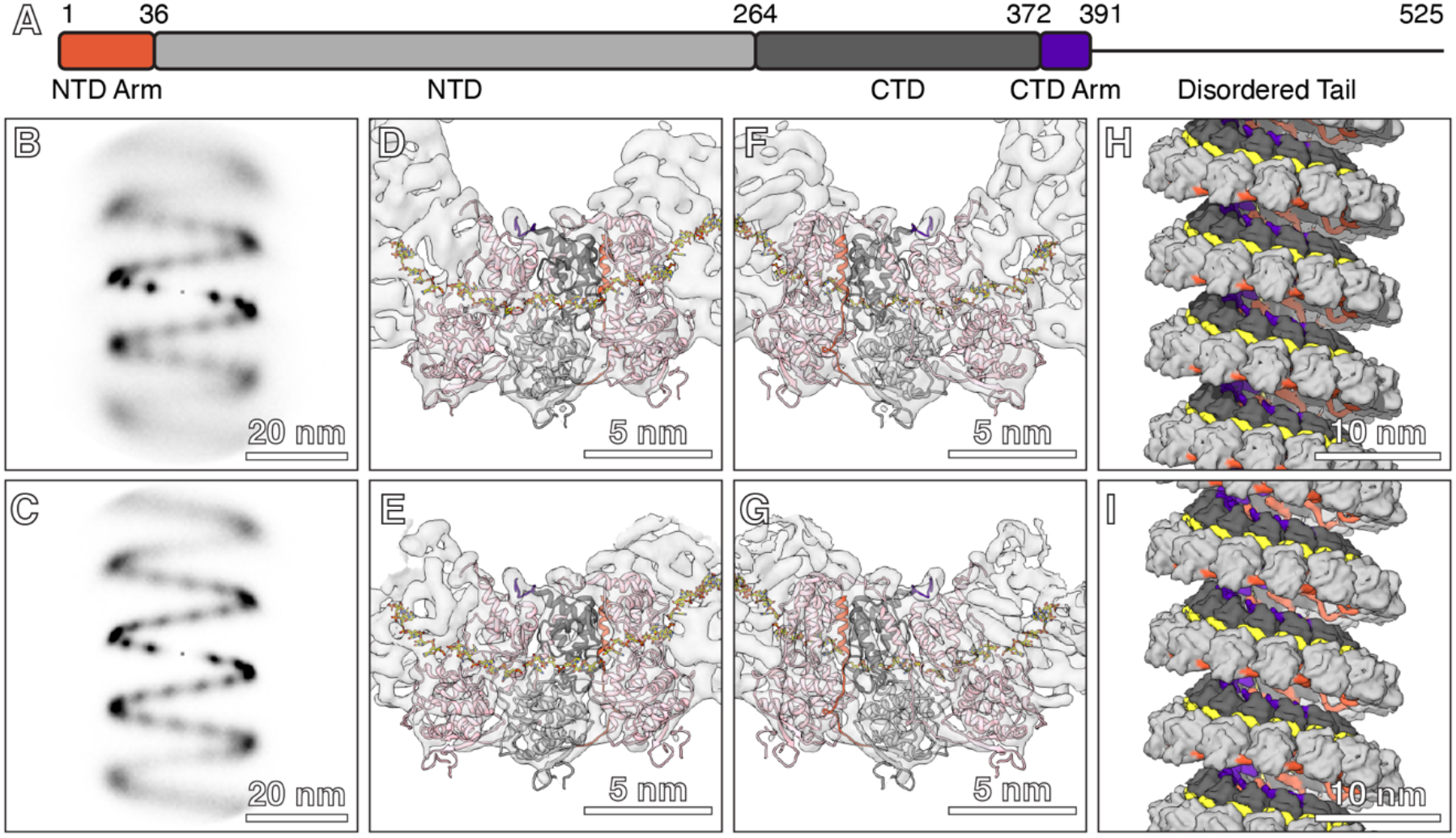
Structure of the NC core. A) Schematic of N showing the main structural domains. Neighbor density maps of B) loose and C) coated NCs. Central subunits from the high-resolution STA maps of loose and coated NC viewed from the top D) and E), and bottom F) and G), of the polar helices. The top end is the pointed end of the polar helix. For each map, 3 subunits are rigid-body fitted (PDB 4UFT), with the central subunit colored as in A) and neighboring subunits in pink; RNA is in yellow. Helical models of H) loose and I) coated NCs; the pointed end is on top. Domains are colored as in A), with RNA in yellow.

To characterize the molecular structure of measles NCs, we determined the structure of loose and coated NCs within intact virions using cryo-ET and STA. Low-resolution STA shows that both types of intact NCs are substantially more flexible than the trypsin-treated NCs used in prior structural studies, which manifests as the loss of structure away from the center of the STA maps (Fig S4). In addition to density maps, STA provides the positions and orientations of each particle in the dataset. To characterize the long-range order of the NCs, we calculated neighbor density maps for each NC type (Fig 2B,C). Neighbor density maps use the positional and orientational data to illustrate the relative spatial distribution of particles in the dataset, with the densities representing the probability of finding a particle in a neighboring position. Sharp densities along the central rung indicate consistent ordering between adjacent subunits, as would be expected due to the daisy chaining of N- and C-terminal arms. The sharpness of the densities decreases between rungs, indicating weaker association of immediate neighbors on adjacent rungs; this reflected as the loss of density in neighboring rungs in the STA maps (Fig S4). Using the neighbor density maps, we calculated the average helical parameters for each NC, with loose having ∼13.2 subunits per turn and a pitch of ∼6.9 nm, and coated having ∼12.8 subunits per turn and a pitch of ∼7.2 nm. Trypsinized NCs have 12.3 subunits per turn and a pitch of 4.95 nm, showing a slight tightening of the helix but a major collapse of the inter-rung spacing (Fig S4D).

For high-resolution STA, we focused on half the central rung in our density maps, resulting in density maps with 8.1 Å and 7.4 Å resolution at the central subunit for the loose and coated NCs, respectively (Fig 2D-G, S5, S6). For coated NCs, STA of the NC results in the reduction of the outer coat density to below the visualization threshold (Fig 2E,G, S4, S6). The subnanometer resolutions of our STA maps enable the visualization of α-helices and the rigid-body fitting of the atomic model (PDB: 4UFT) from helical reconstruction of trypsinized NCs (Fig 2D-G). For both loose and coated NC, key features such as the relative organization of the N- and C-terminal globular domains, the RNA density, and the N- and C-terminal arms are consistent with the atomic model, showing that trypsinization does not affect the NC core. Instead, trypsinization likely removes the C-terminal disordered tail.

While our STA maps only resolve half a rung of structure (Fig S6), we combined the STA maps and atomic models to construct a model of several helical rungs (Fig 2H,I). The ∼2 nm increase in pitch between the *in situ* NC and trypsinized NC structures manifests as large gaps between the rungs, which provide enough spacing to see the back side of the NC from the front view. This gap provides sufficient space for the C-terminal disordered tail to thread out radially from the NC; removal of this tail by trypsinzation would account for the decrease in pitch and condensation of the NC. This also suggests that there are minimal stabilizing contacts between rungs and that the overall helical shape may be determined largely by torsional restraints in the N-N interface. This confers long-range flexibility to loose NCs, while the presence of a coat rigidifies NCs and increases long-range order.

### Nucleocapsids Coats are Formed by the Apo form of M

Prior cryo-ET studies on measles NC used STA to show that the NC coat has a 5-start helical structure^20^, though the limited resolution of their averages were not sufficient to resolve individual subunits. Using an immunosorbent negative stain EM approach, they used anti-M and anti-N-coated grids to pull down NCs from measles-infected cell lysates, showing a higher concentration of coated NCs on the anti-M grids.

Our initial STA focused on the complete tubular coat and confirmed the earlier observation of a left-handed 5-start helical assembly (Fig 3A,B, S7). Orthographic slices show the inner NC layer as a featureless tubular density (Fig S7), indicating that the structure of the NC is, aside from a consistent radial separation, is not correlated with the coat structure. Our initial averages were able to resolve the individual coat subunits, which are a roughly square-shaped density that forms left-handed helices via edge-to-edge interactions (Fig 3A,B, S7). Subunits along each helical start have an average rise of 2.7 nm and rotation of 25.6°; the average distance between helical starts is 7.3 nm.

**Figure 3:**
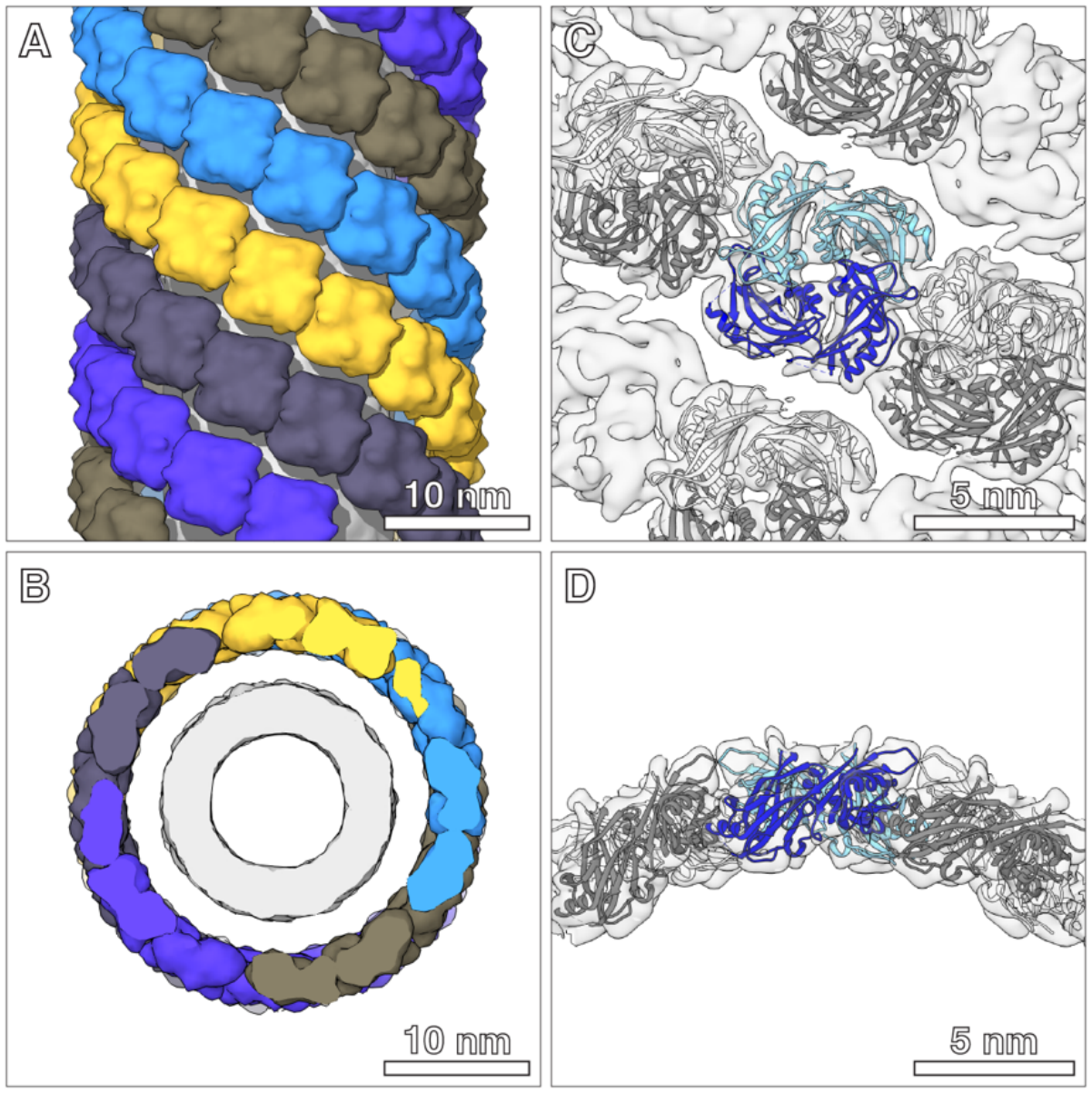
Structure of the NC coat. Model of the 5-star helical symmetry viewed from A) outside the helix and B) as a central cross section. Each helical start is colored differently, with the featureless NC density in grey. Subnanometer STA map with rigid-body docked M (PDB 7SKS) viewed from C) outside the helix and D) in cross section of the central helix. Central dimer colored in blue and cyan, denoting monomeric subunits, with neighboring subunits in two shades of grey.

For improved resolution, we centered our STA analysis around a subunit and its neighbors, resulting in a 7.1 Å resolution map (Fig 3C,D, S8, S9). This resolution allowed us to unambiguously identify this as the measles M protein using rigid-body docking of a previously determined crystal structure (PDB: 7SKS)^18^. Prior work on paramyxovirus M proteins^18^ included structures of Nipah virus M in two structural states, a lipid-bound state (specifically, PI(4,5)P_2_) and lipid-free Apo state; the measles M structure was only determined in the Apo state. The helical subunit of the NC coat consists of a dimer of M in the Apo state (Fig 3C,D), with inter-subunit interactions likely occurring between loops along the edges of the square-shaped subunits. This assembly is distinctly different than prior structural analyses of paramyxovirus matrix layers^21–23^, which appear to contain “corner-to-corner” interactions. Subnanometer STA of Nipah virus matrix layers within VLPs showed that they were assembled with lipid-bound M^23^.

The M-dimer has a roughly square profile with two faces; one face is highly positively charged, which is thought to be the membrane-binding face^18^. In our structure of the NC coat, this positively charged face is on the inner surface, facing the NC core (Fig 4). While the outer surface of the NC core has some negative charge (Fig 4), previous work has shown that association of N and M is mediated by the 3 C-terminal residues of NC^26^, i.e. those within the C-terminal disordered tail. Our docking of the M crystal structure shows no unoccupied densities in our STA map (Fig 3C,D), suggesting that this interaction may be too small to be resolved at our determined resolution.

**Figure 4:**
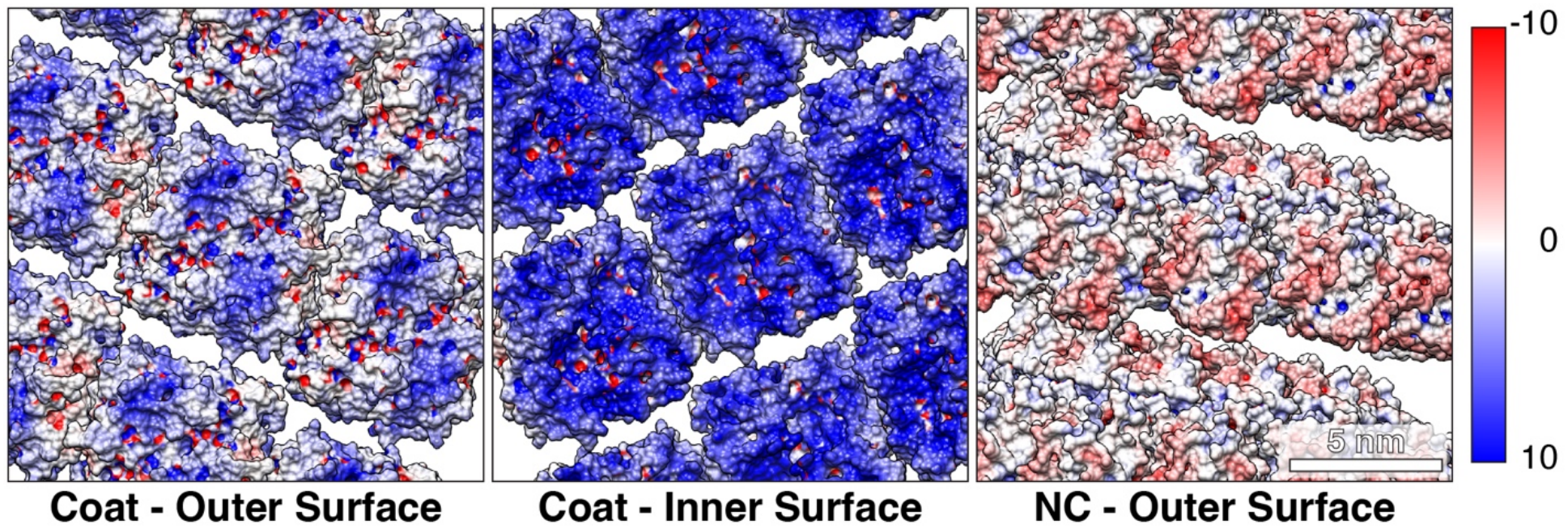
Electrostatic potential maps of the NC and NC coat. Left panel is shows the outer face of the NC coat, middle shows the inner face, i.e. the side facing the NC. Right panel is the outer face of the NC, i.e. the side facing the coat. Colormap units are kcal/(mol·e).

While rare, we observed a single virion containing rigid hollow tubes with diameter consistent with the NC coat (Fig S10). STA of these tubes shows the same left-handed 5-start helical arrangement as the NC coat, despite no underlying NC structure. Interestingly, similar tubular assemblies have been observed in recombinantly-expressed purified measles M assembled in the presence of lipid^18^, though with significantly different diameters: ∼45 nm in the reconstituted tubes rather than the ∼28 nm coat in our structure. The structural analysis of these assemblies was limited to 2D classification of negative-stained filaments^18^, so helical start and handedness were undetermined. Given our *in situ* structural observations, it appears that the assembly of 28 nm M tubes do not strictly require underlying NC scaffold to form, though it may be highly preferred. The larger diameter of the reconstituted tubes may be due to the wider and flatter surface of paramyxovirus M proteins in the lipid-bound state.

### Structural Analysis of the Glycoprotein Layer

Given the relatively large thickness of our specimens and, as compared to the other helical assemblies, the relatively small size of individual glycoproteins, we were more limited in our STA analyses. Additionally, due to the high flexibility and structural heterogeneity of H, we focused our analysis of the glycoprotein layer on the pre- and post-fusion states of F.

For initial STA analysis, we agnostically picked all glycoprotein-like densities radiating outward from the viral envelope. Initial reference-free STA analysis resulted in featureless cylindrical densities normal to the envelope surface packed into a roughly hexagonal lattice (Fig 5A). Neighbor density maps show also show a roughly hexagonal arrangement (Fig 5B), indicating that this is a true distribution of the particles and not an artifact of over-alignment during STA. This is distinct from the previously-observed square-lattice arrangement of F associated with an ordered matrix layer^21,23^.

**Figure 5:**
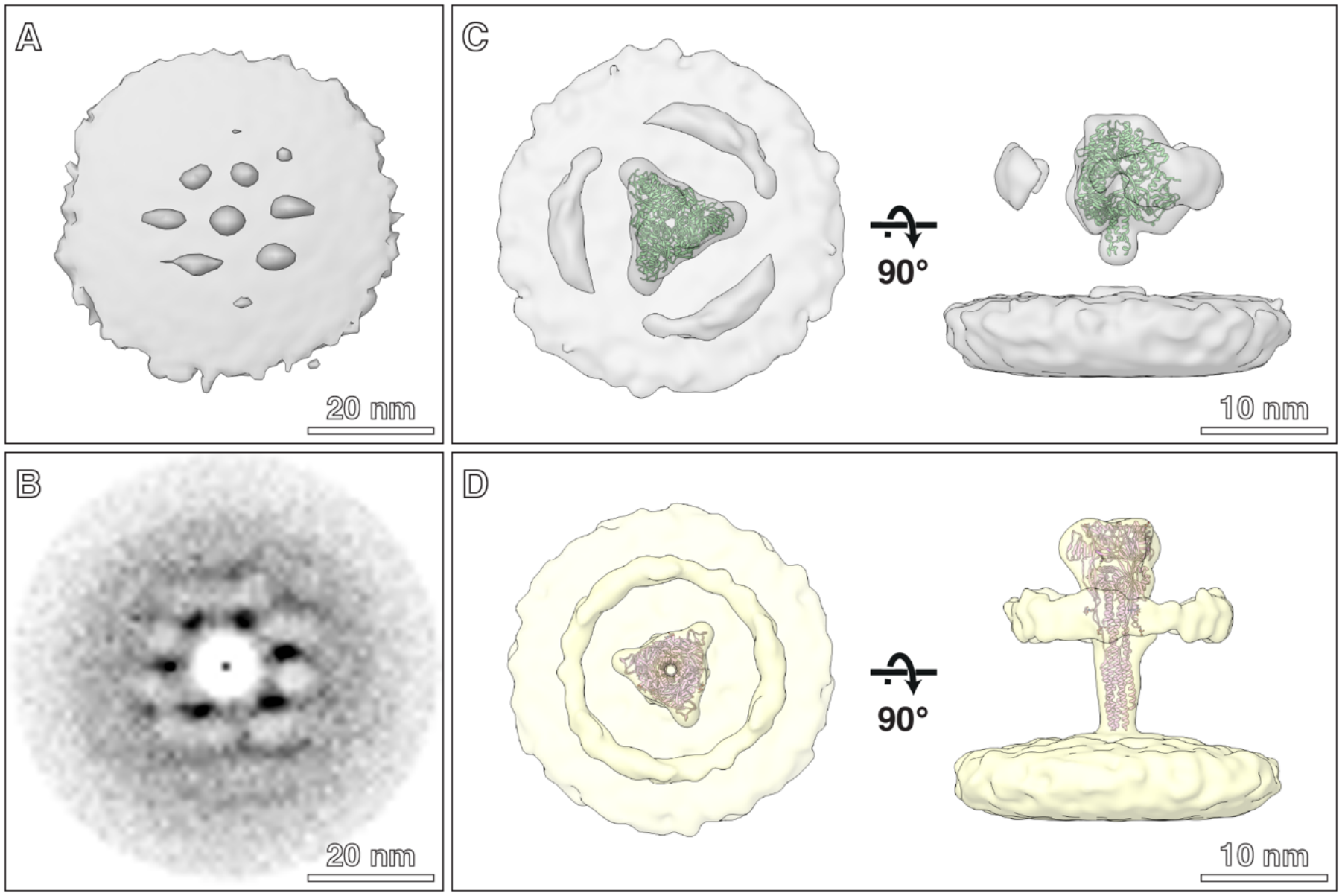
STA of Measles F Protein. A) Low resolution *de novo* STA map from a single tomogram. B) Neighbor density plot of particles in panel A). STA maps from full dataset of F in C) pre-fusion and D) post-fusion state with rigid body fitting of atomic models (PDB 9COE and 8UFT, respectively).

Using previously determined structures of pre- and post-fusion F filtered to 30 Å resolution, we performed multireference alignment on our initial glycoprotein positions. This resulted in 18.1 Å and 16.6 Å STA maps for pre- and post-fusion F, respectively (Fig 5C,D, S11). In these maps, the F proteins are surrounded by featureless densities which take on a 3-fold appearance in the pre-fusion state and a ring in the post-fusion state. This suggests some slight orientational relationship between neighboring particles in the pre-fusion state with no relationship in the post-fusion state. This, combined with our low-resolution observations, suggests that the high concentration of glycoproteins on the envelope cause tight packing into a hexameric array, but individual particles within this array have minimal to no rotational alignment with their neighbors.

In our specimens, we also find large quantities of extracellular vesicles (EVs) coated with glycoproteins (Fig S12). These EVs have a wide range of sizes including small spherical vesicles, large vesicles similar in size to viral particles, and elongated irregular particles. The lumen of these EVs is also similar to the lumen of viral particles (Fig 1, S1, S12), with some being completely transparent and some containing patchy dense phases. We also observe no matrix layers within these particles, suggesting that when expressed at the appropriate levels during viral infection, glycoproteins alone may be sufficient to generate curvature and budding from the plasma membrane. It has previously been observed that the expression of F can generate VLPs^27^.

## Discussion

In this manuscript, we have characterized the molecular architecture of fully-budded intact measles virus particles using cryo-ET and STA. We observe that measles virus forms highly pleomorphic virions that vary in overall dimensions and shape, quantity of packaged genomic material, and density of material within the viral lumens (Fig 1, S1, S3). Genomic material is packaged into NCs, helices which can have a combination of loose uncoated or rigid coated regions. We have determined the structures of the loose and coated NCs (Fig 2), as well as the coat (Fig 3), to subnanometer resolutions. We find that the molecular interactions involved in the assembly of loose and coated NCs are consistent with purified, trypsinized NCs^13^, though with substantially larger helical pitches, likely due to a disordered C-terminal tail that is removed by trypsin. While immunosorbent EM of purified NCs indirectly suggested that the NC coat is formed by the M protein^20^, our STA maps allowed us to directly show that it is formed by the M protein in a lipid-free Apo conformation^18^, different from the lipid-bound conformation expected for matrix formation. We also find there is no ordered matrix layer present in any particle within our dataset.

While our analysis of the glycoprotein layer was more limited, due to a combination of sample thickness and particle size, we observe that the highly concentrated glycoproteins take on a hexameric packing arrangement (Fig 5), distinct from the square arrangement observed when associated with a matrix layer^21,23^. We find that individual F proteins have minimal to no rotational alignment within this packing, so the hexameric arrangement is likely due to tight topological restraints rather than any true lattice formation.

Using cryo-ET, we were able to directly measure the quantity and lengths of NCs in individual viral particles (Fig S3). The quantity of NCs in each viral particle is variable and does not appear to be correlated with the volume of the viral particles. In other mononegavirus families, such as the bullet-shaped Rhaboviridae^28,29^ and filamentous Filoviridae^30–32^, the packaging of the NCs is structurally tied to their linear morphology, making length, volume, and genomic content more directly related. This suggests NC trafficking and matrix assembly during budding of these viruses needs to be well coordinated for the formation of filamentous particles. The amorphous morphology of measles virus suggests that NC trafficking to budding sites may not be as tightly choreographed with virion budding, which may lead to variability in the number of NCs packaged.

We find that the majority of NCs in our dataset are too short to contain a full genome (Fig S3D) and may instead package DVGs. DVGs arise during viral replication due to failures in the processivity of the RdRp, leading to early termination and truncated genomes; reattachment of the RdRp can also lead to the formation of copy back DVGs^33,34^. As DVG formation is driven by early termination, they still contain the necessary packaging sequences and are capable of transcription and replication. DVGs are often thought of as detrimental to the virus, as their shorter length results in faster replication than full genomes, leading to an increasing percentage of DVGs over time. Variability in the number of NCs packaged may help mitigate this effect, as it reduces the number of particles with only DVGs. Furthermore, DVGs are not completely detrimental to the virus, as they have been implicated in the establishment of persistent paramyxovirus infections^34–36^; variability in NC packaging and the inclusion of DVGs may help facilitate this process.

In our dataset, we noted that the viral lumen (Fig 1, S2, S3), i.e. the space not occupied by NCs, varies in density between viral particles. In particles with high density, the dense phase is reminiscent of viroplasm or viral factories^37–39^, molecular condensates where viral transcription and assembly occur. The phase-separated nature of this density seems particularly apparent in particles with patchy density (Fig 1, S1) or disrupted particles (Fig S2), where the dense phase remains associated with NCs and viral membranes. Recent work on RSV^40^, which was only recently reclassified from Paramyxoviridae to Pneumoviridae^41^, proposed the idea of pre-replication centers, where viral particles with higher concentrations of viral factory components are more likely to successfully initiate the formation a viral factory for transcription and successful infection. It is possible that our observed variance in lumenal density is an indicator of pre-replication centers, though further characterization is required.

We did not observe any ordered layers of density underneath the viral envelope (Fig 1, S1), showing that our particles do not contain an assembled matrix layer. Previous cryo-ET on purified viral particles have also observed this^20^, while cryo-ET of measles particles assembling on cell surfaces show areas with 2D checkerboard-like lattices^21^. In such lattices, the matrix layer is suggested to be composed of M subunits interacting via their corners, which is distinctly different to the edge-to-edge interactions of M in the NC coat (Fig 3, S7). While this lack of a matrix layer may be due to disruption caused by ultracentrifugation, we believe this is unlikely as cryo-ET of ultracentrifuged purified NDV^22^ and Nipah virus VLPs^23^ have shown intact matrix layers. In the case of NDV, matrix layers only partially coat the viral envelope and were only observed in 10% of the virions. Nipah virus VLPs had nearly complete matrix layers and were well-ordered enough to yield 7 Å resolution structures by STA. Immunosorbent cryo-ET of HPIV3^42^, as well as our own on measles (Fig S13), have shown similar morphologies to our purified measles particles, also without an ordered matrix layer. As such, it is possible that the matrix layer disassembles after budding or that matrix assembly is not strictly required for measles budding, though this may differ between paramyxoviruses. In our dataset, we often find EVs coated with glycoproteins, which can be of similar size to viral particles, suggesting that the glycoproteins are capable of driving membrane curvature during virus infection; VLP formation has been observed in the expression of F alone^27^. As such, interactions between measles glycoproteins and NCs may be sufficient to generate virions.

Paramyxovirus M proteins are thought to have at least two conformational states: a lipid-free Apo state and a lipid-bound state that is necessary for trafficking to the host membrane^18^. By determining the molecular structure of the NC coats at subnanometer resolution (Fig 3), we show that it consists of a helical assembly of M in the Apo state. That M is in the Apo state, combined with the observation that the putative membrane-binding domain faces towards the NC and away from any potential membrane surface, suggests that formation of the M coat is on a distinct pathway from M that traffics to the plasma membrane. It is unclear what purpose the coat serves, though it has been suggested that M-binding to N can regulate viral RNA synthesis^26^; the NC coat may prevent the RdRp from accessing the genome, marking the NC as ready for packaging. However, we find that the M coating can be sparse when present and is absent in nearly 1/3 of the particles in our dataset, so it is not a requisite for packaging. For loose NCs, we do not observe any active transcription complexes, suggesting that coating is also not required to prevent transcription in preparation for packaging.

Overall, our findings show that fully-budded measles virus forms highly pleomorphic particles that package varying numbers of NCs, most of which likely encapsidate DVGs. We observed no matrix layer on these particles, suggesting that either the matrix layer disassembles after budding, or that membrane curvature is driven by the high concentration of glycoproteins on the envelope surface. The lack of a matrix layer and variability in NC packaging suggests that unlike other mononegaviruses, where matrix assembly and coordinated NC packaging seem to drive virion formation, measles particles have a less regulated process. This is potentially advantageous in that it decreases the likelihood of a particle with only DVGs, which can be important to establishing persistent infections. We show that NC coats are formed by M in the lipid-free Apo state, suggesting that they assemble via a different pathway to membrane-associated M. How consistent these findings are for other paramyxoviruses is unclear and further structural studies across this viral family are necessary.

## Acknowledgements

This work was supported by US National Institutes of Health grant DP2GM146321 (to WW). WW is a Pew Scholar in the Biomedical Sciences supported by the Pew Charitable Trusts. This work was conducted in part using the resources of the Advanced Computing Center for Research and Education at Vanderbilt University, Nashville, Tennessee, USA. Cryo-ET data collections were conducted at the Center for Structural Biology Cryo-EM Facility at Vanderbilt University. Initial grid screening was conducted using the facility’s Glacios cryo-TEM, which was acquired by NIH grant S10 OD030292-01. We would also like to thank Mart F. Last for useful discussions on segmentation using Ais and Viraj V. Upadhye for advice on virus purification.

## Materials and Methods

### Virus Culture

MRC-5 cells (ATCC CCL-171) were grown in one T225 flask to 80–90% confluency and then infected with the Edmonston strain of measles virus (ATCC VR-24). For virus stocks, cells were infected at a multiplicity of infection (MOI) of 0.1, while for structural studies, cells were infected at an MOI of 1. Cell culture supernatants were collected 4 days post-infection.

### Virus Purification

Virus-containing cell culture supernatants were clarified by centrifugation at 1,000 × g for 10 min and then inactivated using either UV irradiation or chemical crosslinking with glutaraldehyde. UV-inactivated specimens received a dose of 100,000 µJ/cm² using a UV crosslinker with 254 nm wavelength. Chemically inactivated specimens were incubated with 0.25% glutaraldehyde for 30 min on ice. The inactivated, clarified supernatants were layered over a 15% sucrose cushion prepared in buffer containing 50 mM Tris (pH 7.5), 150 mM NaCl, and 10 mM EDTA and pelleted by ultracentrifugation at 110,000 × g for 1 h. The resulting pellets were resuspended in same buffer and loaded onto an OptiPrep step gradient, consisting 10%, 15%, 20%, and 30% steps, and centrifuged at 75,000 × g for 1 h. The virus-containing band at the 15–20% interface was collected, diluted in the buffer, and pelleted again at 75,000 × g for 1 h. The final pellet was resuspended in approximately 50 µL of the buffer for cryo-ET grid preparation. A Beckman-Coulter SW41 Ti rotor and 13.2 mL Ultra-Clear ultracentrifuge tubes were used for all ultracentrifugation steps.

### Grid Preparation

For cryo-ET, purified MeV was mixed with 10 nm BSA-coated gold fiducial beads at a 20:1 ratio. A 3.5 µL aliquot of the sample was applied to the front side of a glow-discharged Quantifoil Cu R2/2 300-mesh grid, and 1 µL buffer was applied to the back side. Grids were back-blotted for 2.5 s using a Leica EM GP2 plunge freezer at 12 °C and 95% relative humidity, and plunge-frozen in liquid ethane.

### Immunosorbent Grid Preparation

For immunosorbent cryo-ET, Quantifoil Cu R2/2 300-mesh grids were glow discharged and coated with anti-hemaglutinin monoclonal antibodies (Sigma MAB8905) at a concentration of 0.1 mg/mL for 10 minutes. Grids were then washed twice with phosphate buffered saline (PBS) and then placed on 35mm cell culture dish and covered with virus-containing cell culture supernatant for 30 min at 4°C with gentle rocking. Grids were then washed twice with PBS and plunge frozen using a Leica EM GP2 as described above.

### Cryo-ET Data Collection

Initial specimen screening was performed using a ThermoScientific Glacios equipped with a Falcon 4i camera using EPU. High-resolution cryo-ET data collection was performed on a ThermoScientific Titan Krios G4 equipped with a Gatan BioQuantum energy filter set to 10 eV slit width and K3 camera operating in counting mode. We used either ThermoScientific Tomography 5 or SerialEM ^43^for tilt-series collection, using a dose-symmetric scheme from -60° to 60° with 3° increments and exposures of ∼3 e/Å^2^ per tilt image. Defocus ranged from -3 µm to -5 µm with 0.25 µm increments. For specific parameters, refer to Supplementary Table 1.

### Cryo-ET Data Processing

All pre-processing steps were performed using TOMOMAN^44^. Frames were aligned with MotionCor3^45^ and exposure filtered^46^ using TOMOMAN’s internal algorithm. Exposure filtered stacks were aligned in IMOD^47^ using manual fiducial-based alignment. After alignment, tilt-dependent defocus was estimated using tiltCTF^48^. For visualization, tomograms were denoised and missing-wedge compensated using IsoNet2^49^. For STA, tomograms were 3D CTF-corrected via phase flipping and reconstructed using novaCTF^50^.

### NC Tracing and STA

For our structural analyses, only intact virions were used for analyses. For high-resolution STA, only the UV-crosslinked dataset was used as the glutaraldehyde data resulted in lower resolutions. NCs were first segmented by training a 2D model in Ais^51^ using IsoNet2 reconstructed tomograms. These initial segmentations were used to guide the manual segmentation. Manual segmentation was performed in UCSF Chimera^52^ using the Volume Tracer tool to trace along the center of each filament, taking into account filament polarity, presence of coat, and continuity of segments. These traces were then used to generate splines and initial particle positions were placed along these splines, targeting 2x sampling rate along the filaments and a 2x rotational sampling rate with a goal of 4x particle oversampling.

Coated and uncoated NCs, as well as NC coats, were each processed independently. STA was performed using STOPGAP^53^. For NCs, initial references were generated via *de novo* averaging starting with 1 tomogram and expanding to 10 tomograms. Shifts and rotations were restricted with the goal of obtain alignment on all NC subunits within the dataset. 8x binned tomograms were primarily used to align particles to the filament axes, while alignment of individual subunits required the higher-resolution information in the 4x binned tomograms. After convergence, overlapping and low-scoring particles were removed to generate initial references. After initial reference generation, the full datasets were aligned using these references at 4x binning. Overlapping and low-scoring particles were again removed and the dataset was split into half-sets for further processing at 2x binning, focusing on half the central rung. After 2x binning, the TOMOMAN/STOPGAP projects were exported to Warp/M^54,55^ for refinement at 1x binning. The resolution of the final maps were estimated using Fourier Shell Correlation, focusing on the central subunit; final maps were sharpened with a b-factor of -100. For particle counts, refer to Supplementary Table 2.

### Electrostatic Calculations

Models of the NC core and coat were generated by rigid-body docking atomic models into our EM density maps using the fit-in-map tool in UCSF Chimera. Fitted models were exported as PDB files and converted to PQR files using pdb2pqr^56^; PQR files were used to calculate electrostatic potentials using APBS^57^. Figures were generated using UCSF Chimera to calculate surface representations of each model colored with the electrostatic potentials using the surface color tool.

### Glycoprotein Picking and STA

For glycoprotein processing, only the intact particles used for NC STA were used. Membranes were segmented using membrain-seg^58^ on IsoNet2 tomograms, using the connected component function to define each particle. A 2D Ais network was then trained on IsoNet2 tomograms to detect individual glycoproteins. Initial positions were generated using the Ais blob picker tool and only those within 20 voxels of the target virions were kept. False positives occurring inside of virions were manually removed. Initial out-of-plane Euler angles were assigned using the shortest vector between picked points and segmented membranes; in-plane Euler angles were randomized.

After particle picking, initial *de novo* STA was performed on one 8x binned tomogram using a full 360° in-plane search with no symmetry applied. This resulted in a hexameric array of assemblies. This was then used to align the full dataset at 8x binning while applying C6 symmetry. The dataset was then manually cleaned to remove particles that drifted off the membrane surface. Cleaned particles were aligned for 1 iteration at 4x binning. Particle positions were unbinned to 2x binning and multireference alignment was performed using previously determined structures of pre-fusion (EMD 42595) and post-fusion (EMD 42539) F filtered to 30 Å resolution as initial references.

---

**Supplementary Table 1:**
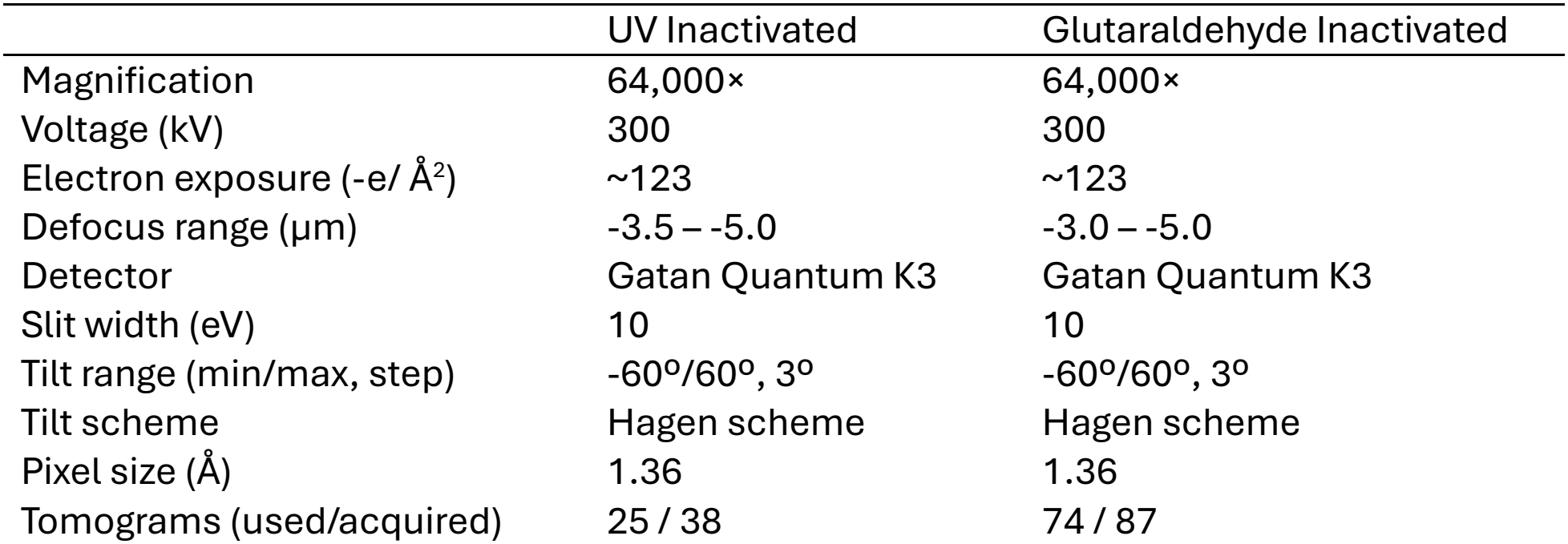
Summary of tomographic data collection parameters.

**Supplementary Table 2:**
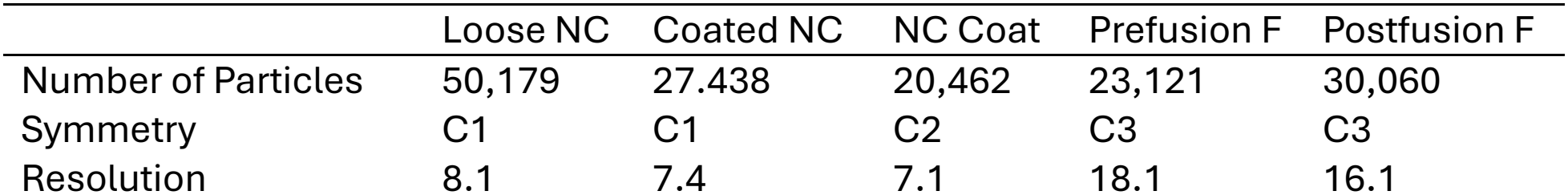
Summary of STA parameters.

**Supplementary Figure 1:**
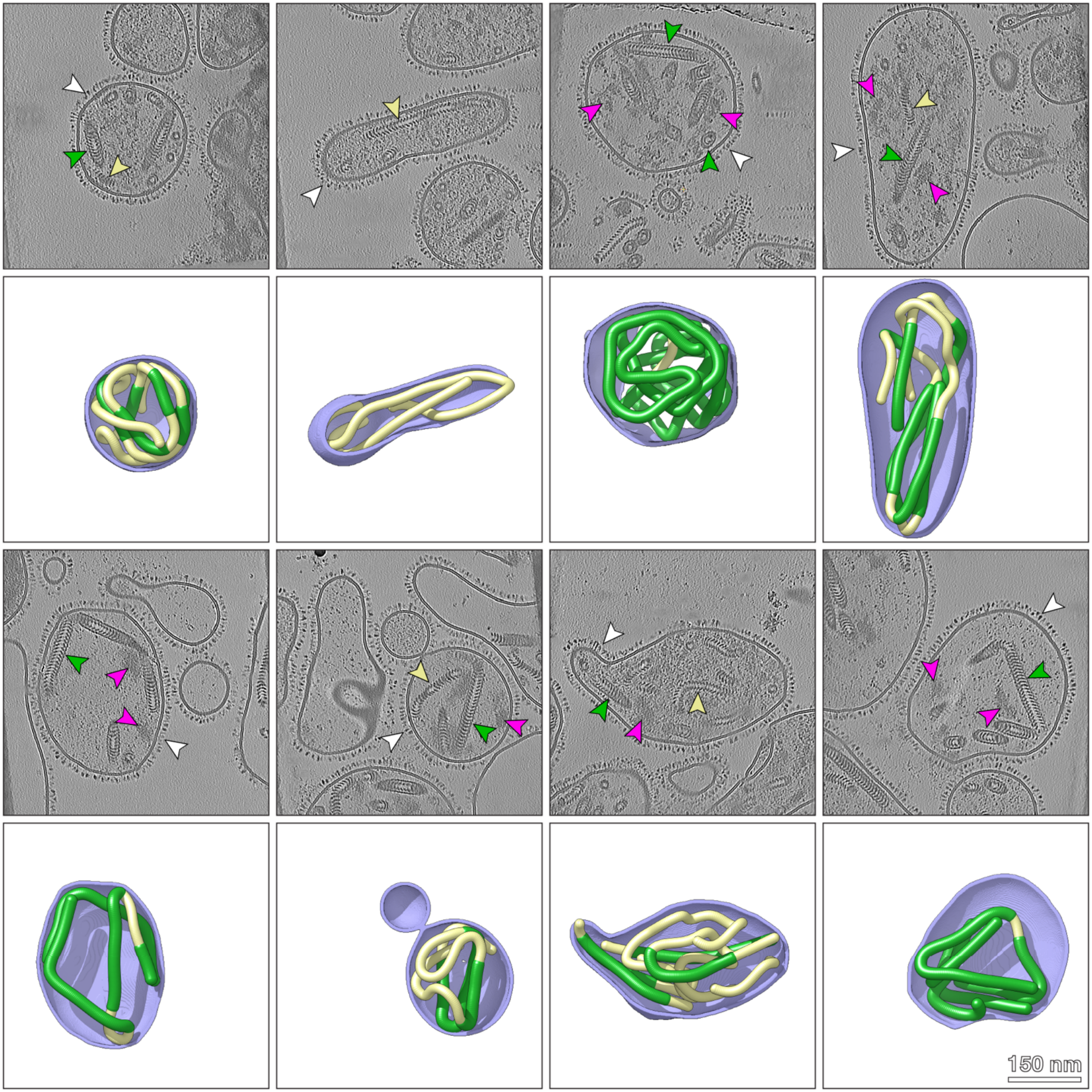
Expanded panel of measles virions. Tomographic slices in first and third rows, with corresponding segmentations in the second and fourth frows. Tomographic slices through the centers of measles virions, showing the pleomorphism in size, shape, and luminal density. White arrowheads indicate glycoprotein layer, yellow indicate loose NCs, green indicates coated NCs, and magenta indicates dense phases within viral lumens. Segmentations include the membrane envelope (purple) and loose and coated NCs (yellow and green, respectively); top of membrane segmentations are cut to show inner contents.

**Supplementary Figure 2:**
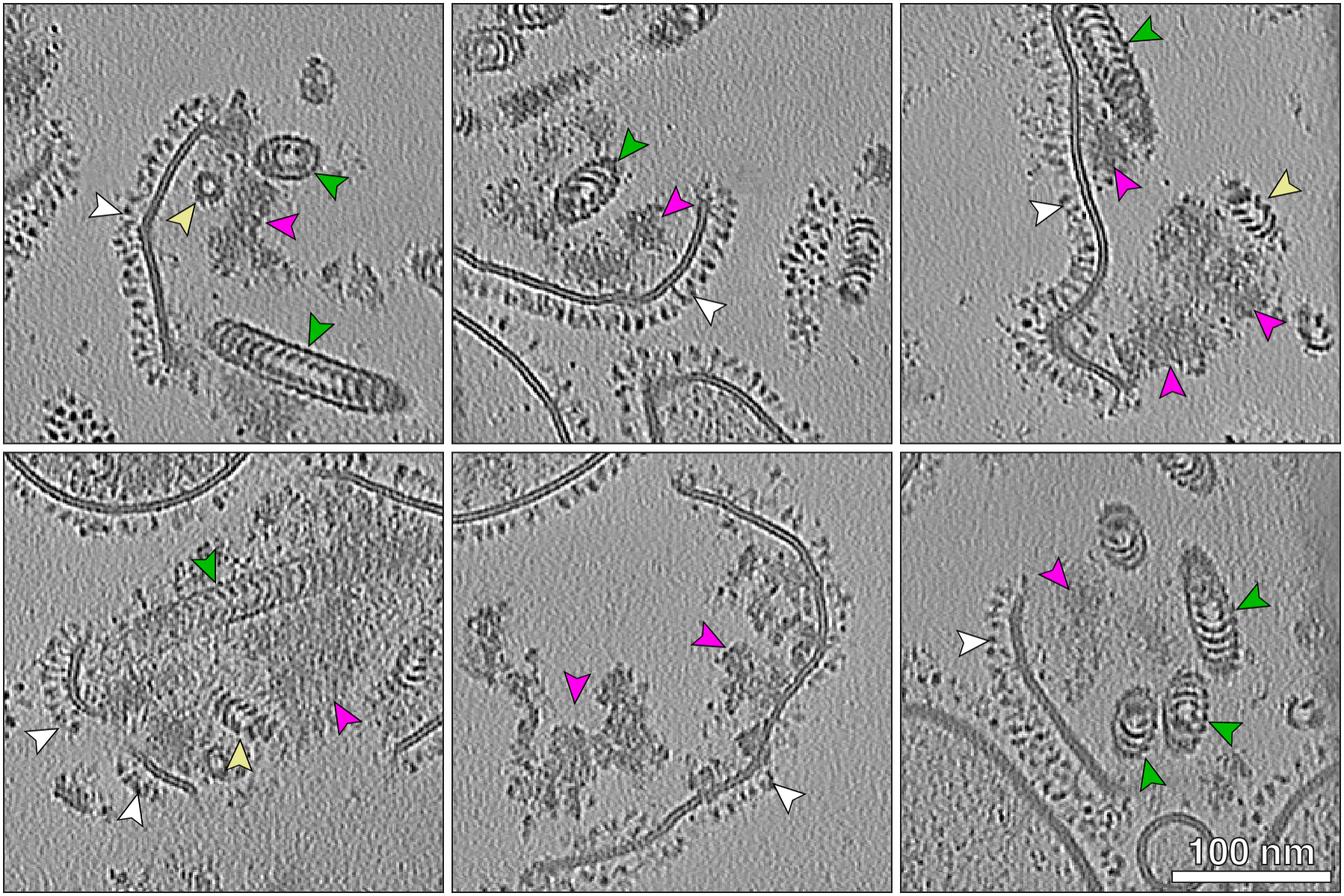
Tomographic slices of disrupted measles particles. White arrowheads indicate glycoprotein layer, yellow indicate loose NCs, green indicates coated NCs, and magenta indicates dense phases. The persistence of dense phases around glycoprotein-containing membranes and NCs suggest that they may be molecular condensates.

**Supplementary Figure 3:**
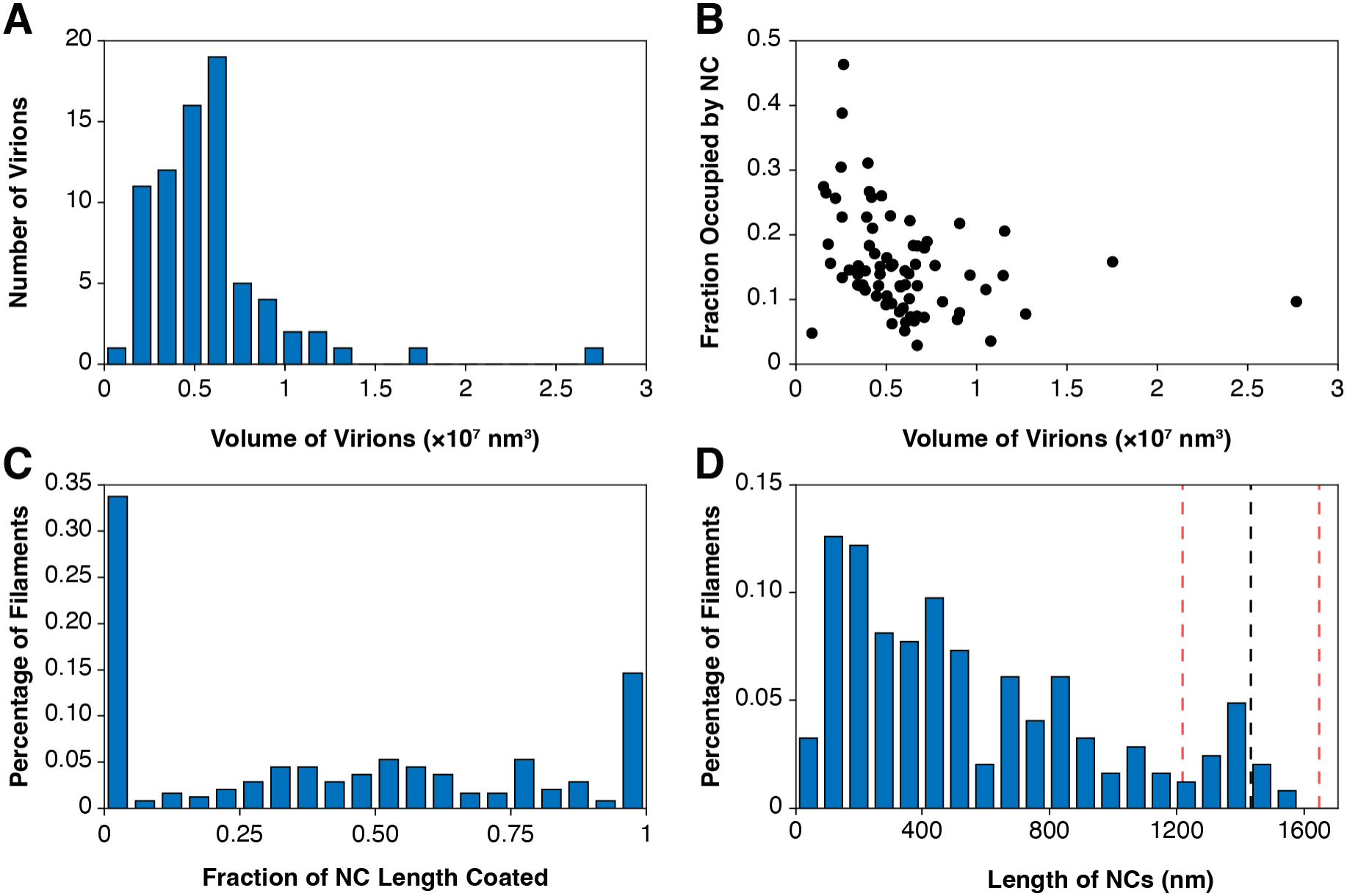
Quantitation of NCs and Virion Volumes. A) Histogram of virion volumes. Due to particle thickness, membrane segmentations were incomplete for most particles, so volumes were estimated using the lengths of the three primary axes. B) Scatter plot of fraction of volume occupied by NCs versus virion volume. Volume of NCs were calculated using the lengths from NC segmentation and the diameters of 20.5 nm and 28.0 nm for loose and coated NCs, respectively. C) Histogram of the fraction of NC length that is coated. This is calculated as length of coated region divided by total length. D) Length of each NC. Black vertical line indicates the 1427 nm genome length, with red lines representing ±15% error.

**Supplementary Figure 4:**
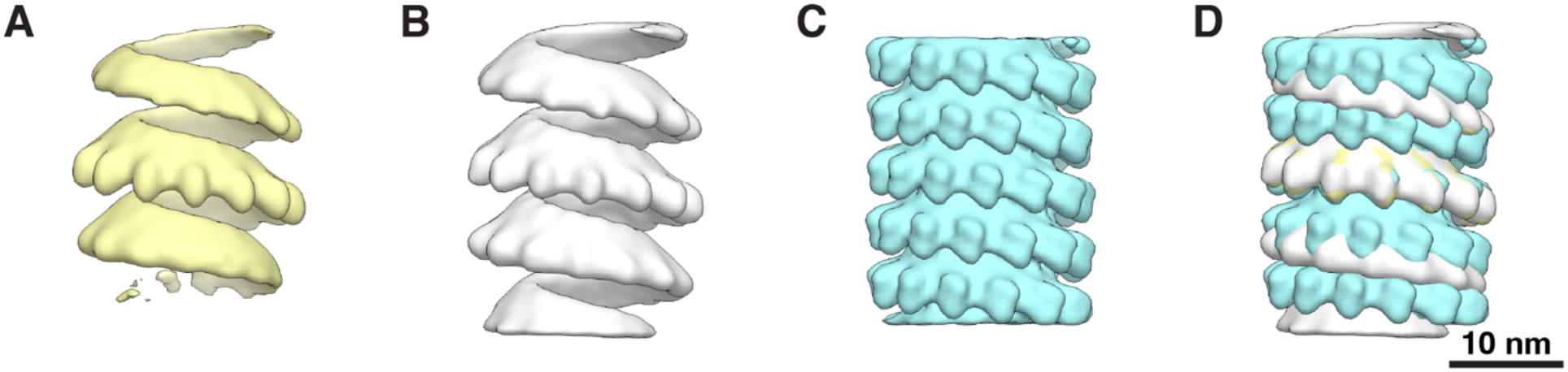
Low resolution comparisons of NC structures. All maps are low pass filtered to 20 Å resolution. Low resolution STA of A) loose and B) coated NCs. Alignment was focused on the central rung; loss of structure away from the central rung is indicative of flexibility in the specimen. C) Low pass filtered helical reconstruction of purified, trypsinized NC (EMD: 2867). D) Overlay of all maps, aligned to the front-center subunit. Despite loss of structure, loose and coated NC maps overlap well, indicating similar helical symmetries. Trypsinized NC as a notably smaller pitch.

**Supplementary Figure 5:**
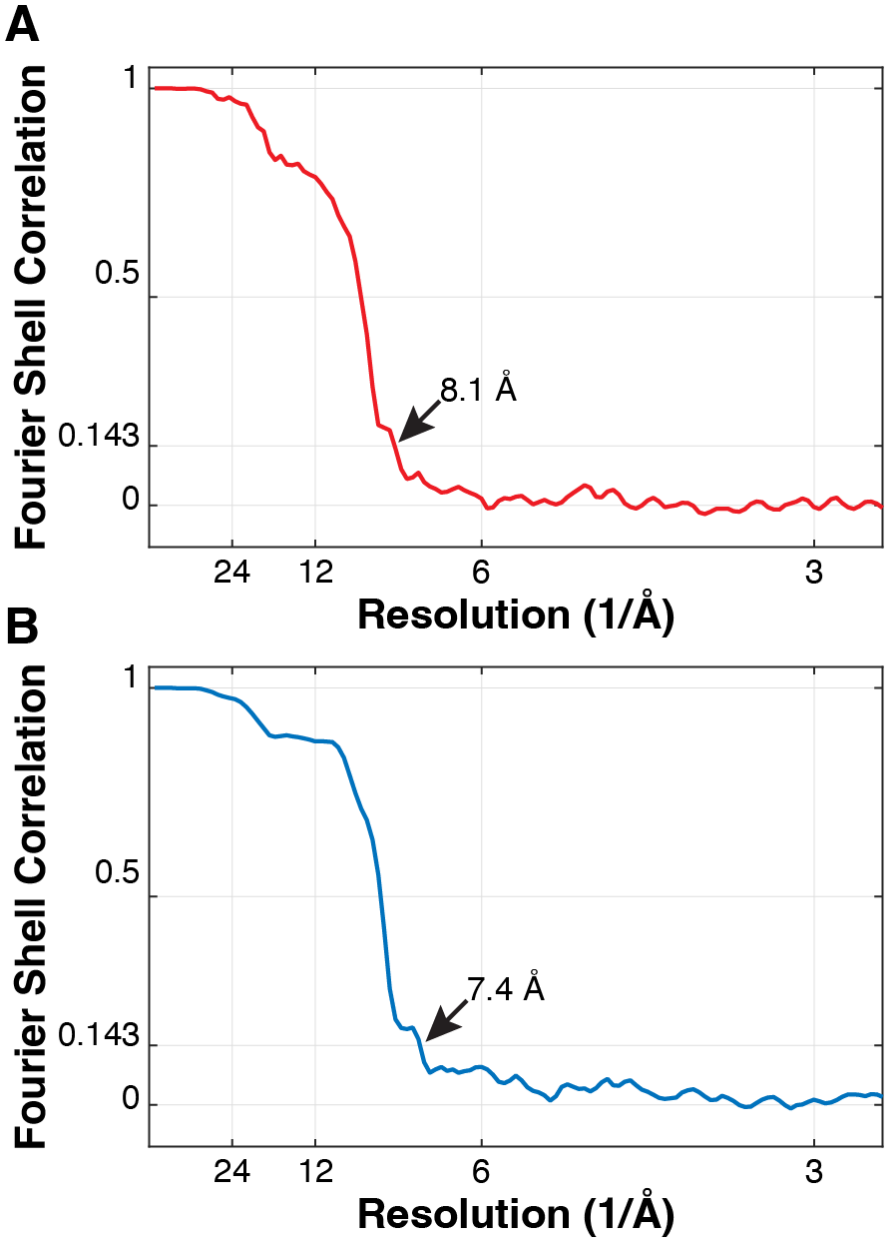
Fourier Shell Correlations of loose and coated NC STA maps. A) loose and B) coated.

**Supplementary Figure 6:**
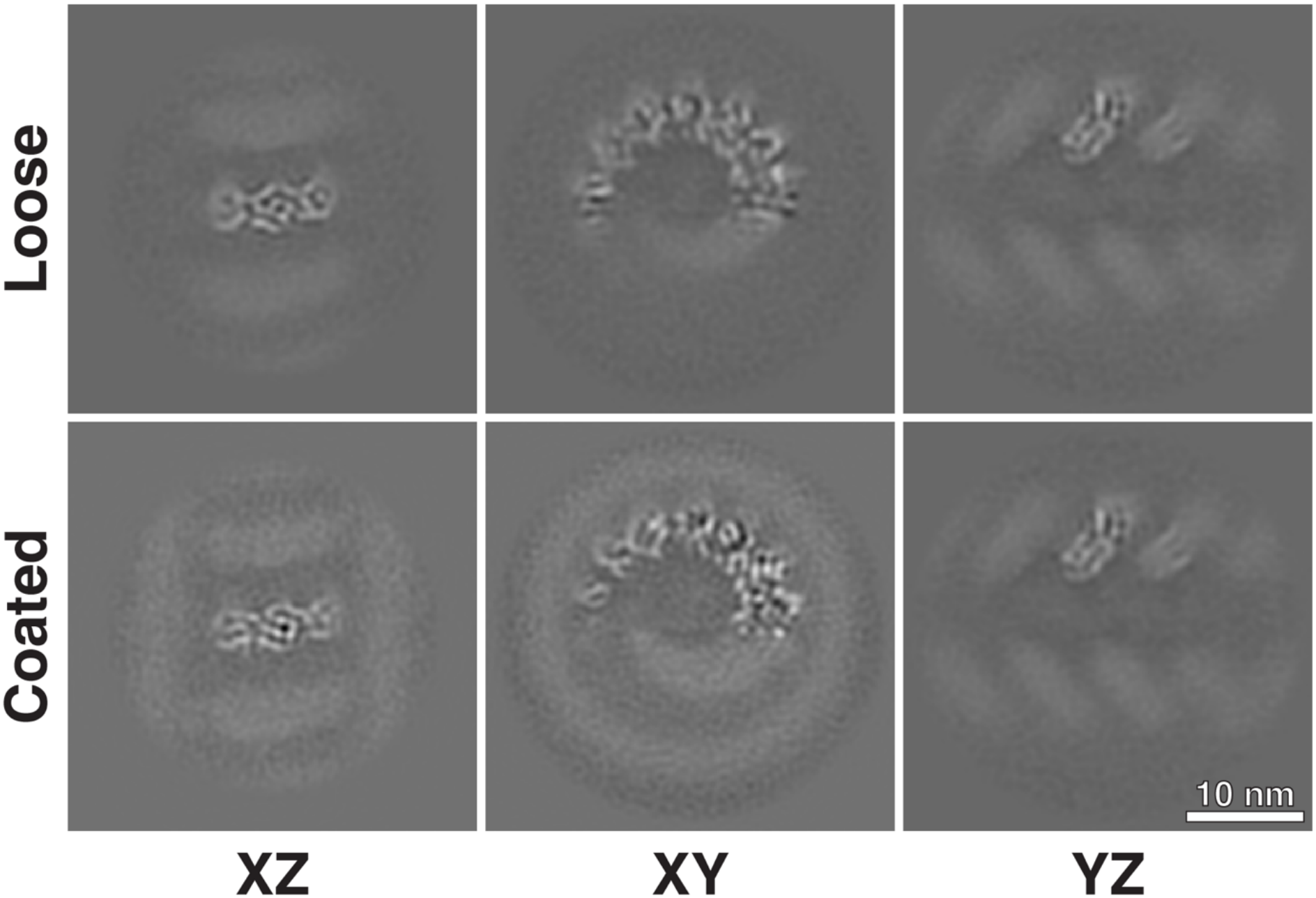
Orthographic slices of STA maps of NC. Rows are loose and coated NC, from top to bottom. Columns are slices along the indicated planes. Orthographic slices show secondary structure features consistent with subnanometer resolutions. For the coated NC, the coat appears as a low-intensity featureless tubular density.

**Supplementary Figure 7:**
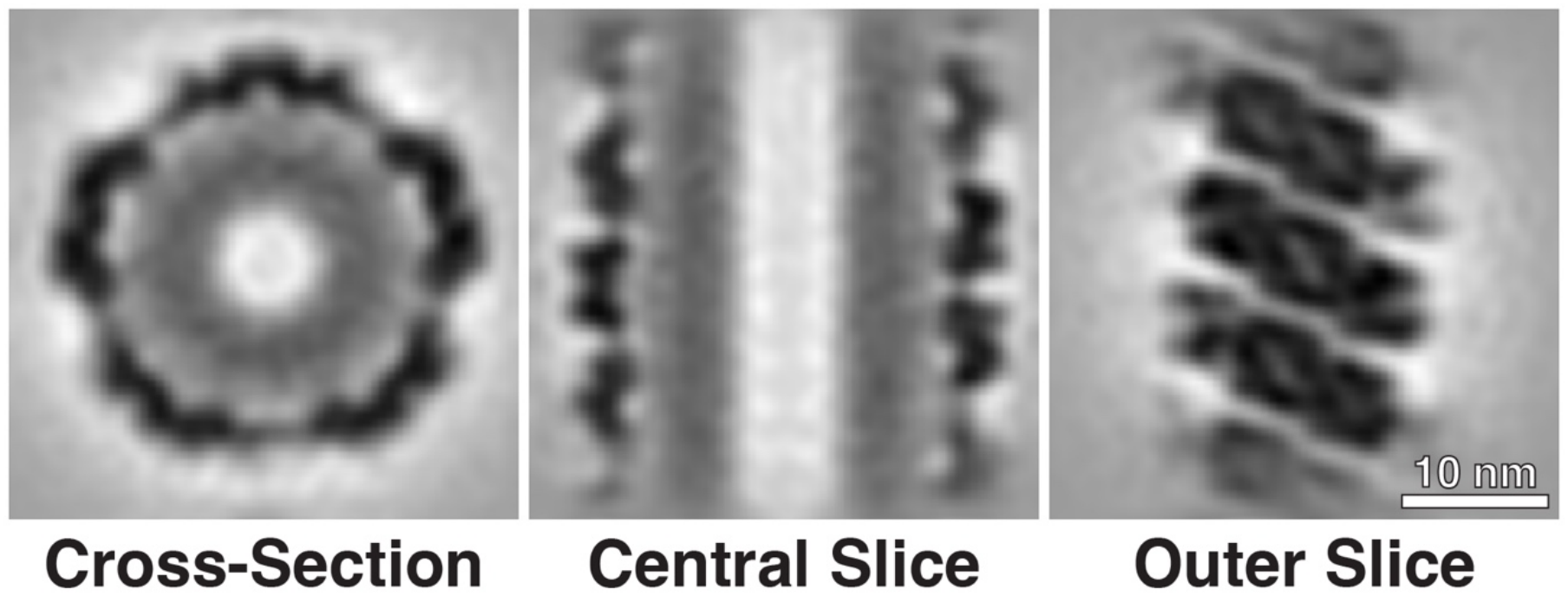
Orthographic slices through low resolution STA maps of the NC coat. Cross-section slice shows the 5 helical starts. Cross-section and central slice show the coated NC as a tube of featureless density. Outer slice shows the square-shaped subunits that build the 5-start helical assembly.

**Supplementary Figure 8:**
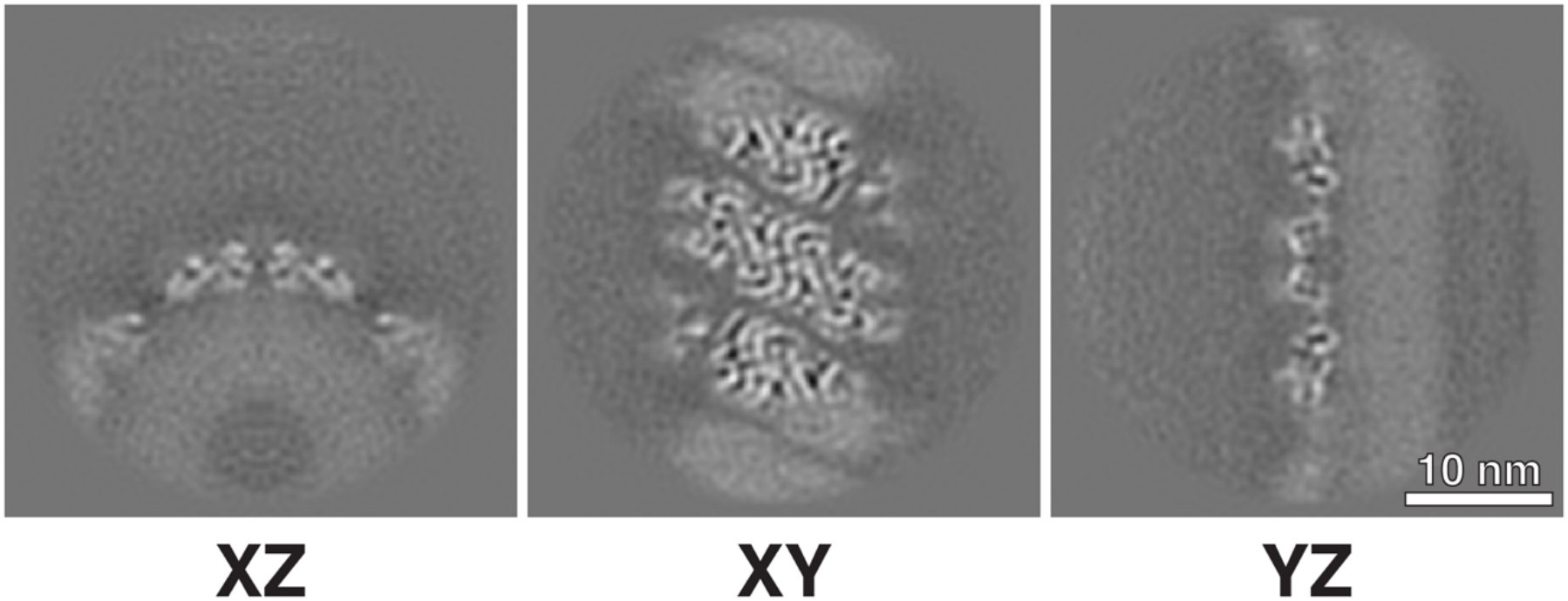
Orthographic slices through high resolution STA maps of the NC coat. Columns are slices along the indicated planes. Orthographic slices show secondary structure features consistent with subnanometer resolutions. The NC appears as a low-intensity featureless tubular density.

**Supplementary Figure 9:**
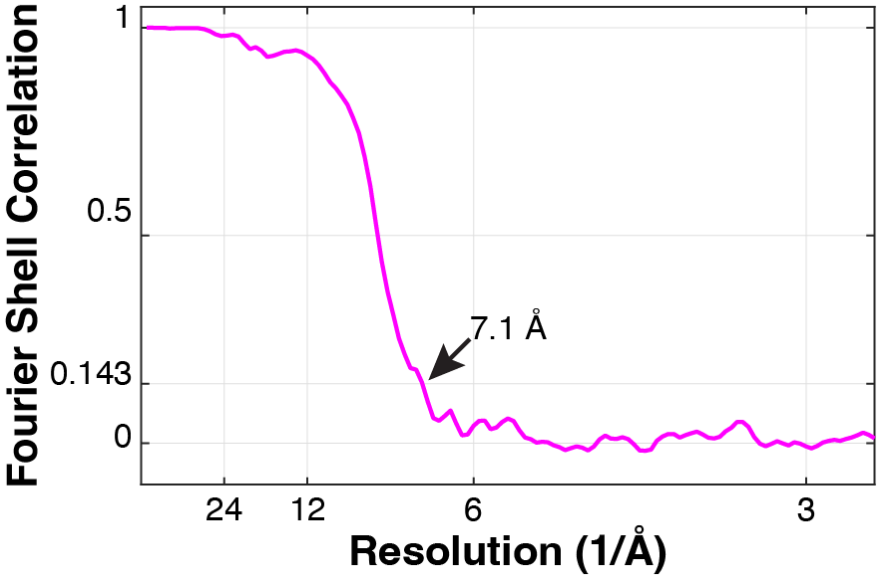
Fourier Shell Correlations of the NC coat.

**Supplemental Figure 10:**
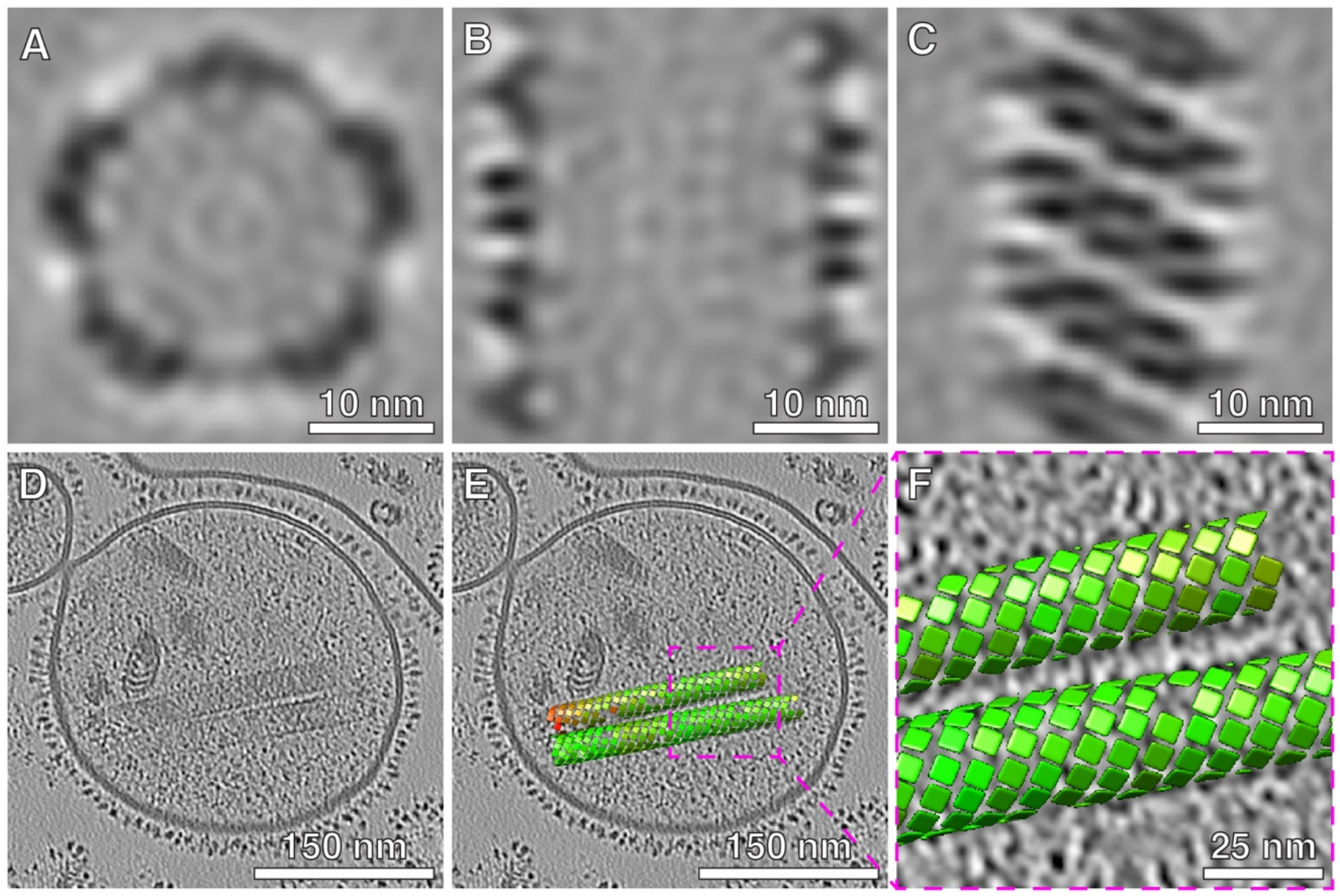
Structure of NC-less M tubes. A) Cross section, B) central, and C) outer surface orthographic slices through STA map of NC-less M tubes. Unlike the structure shown in Fig S7, there is no inner unstructured tubular density. D) Tomographic slice through the source tomogram. E) Tomographic slice as in D) with positions and orientations of M dimers, as determined by STA, overlaid. F) Detailed view of lattice as indicated in E).

**Supplementary Figure 11:**
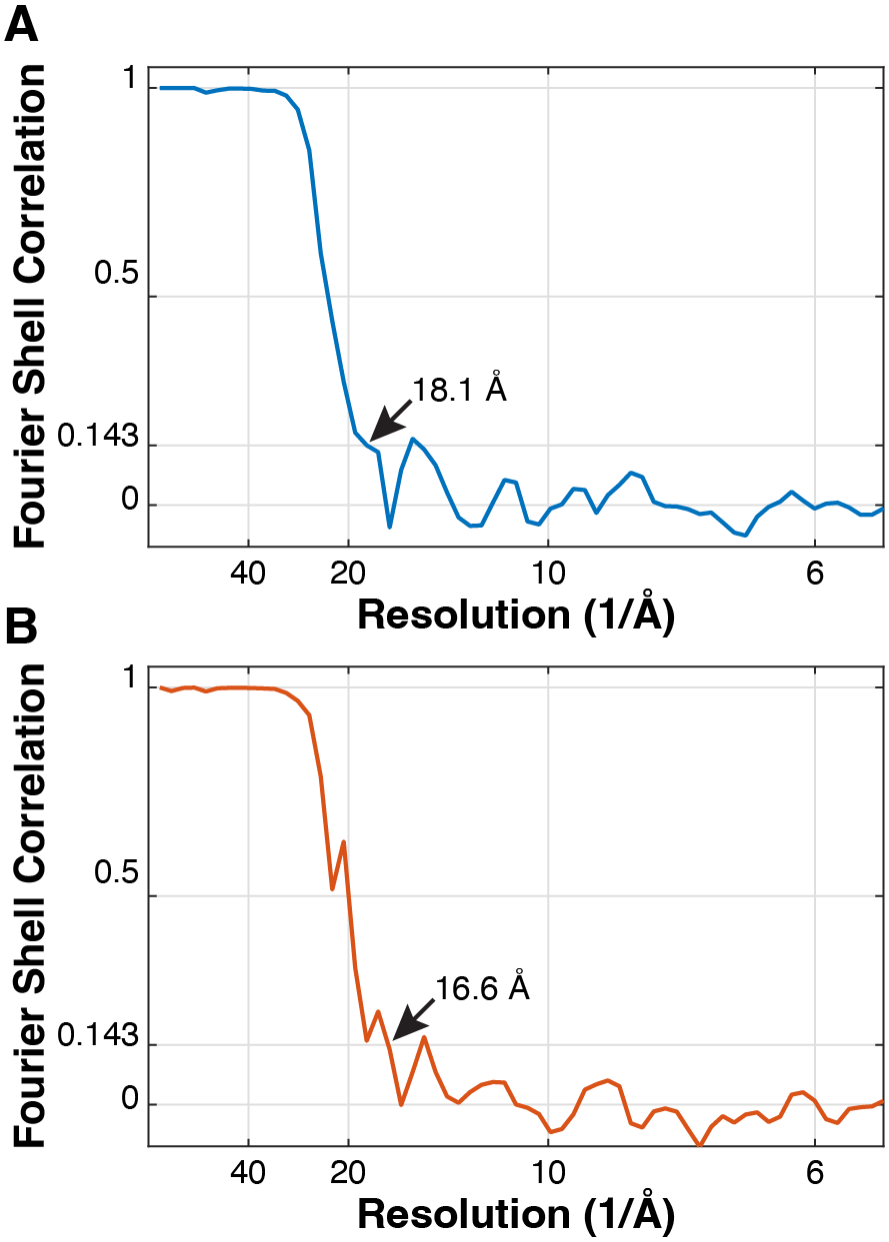
Fourier Shell Correlations of pre-fusion and post-fusion F STA maps. A) Pre-fusion and B) post-fusion F.

**Supplementary Figure 12:**
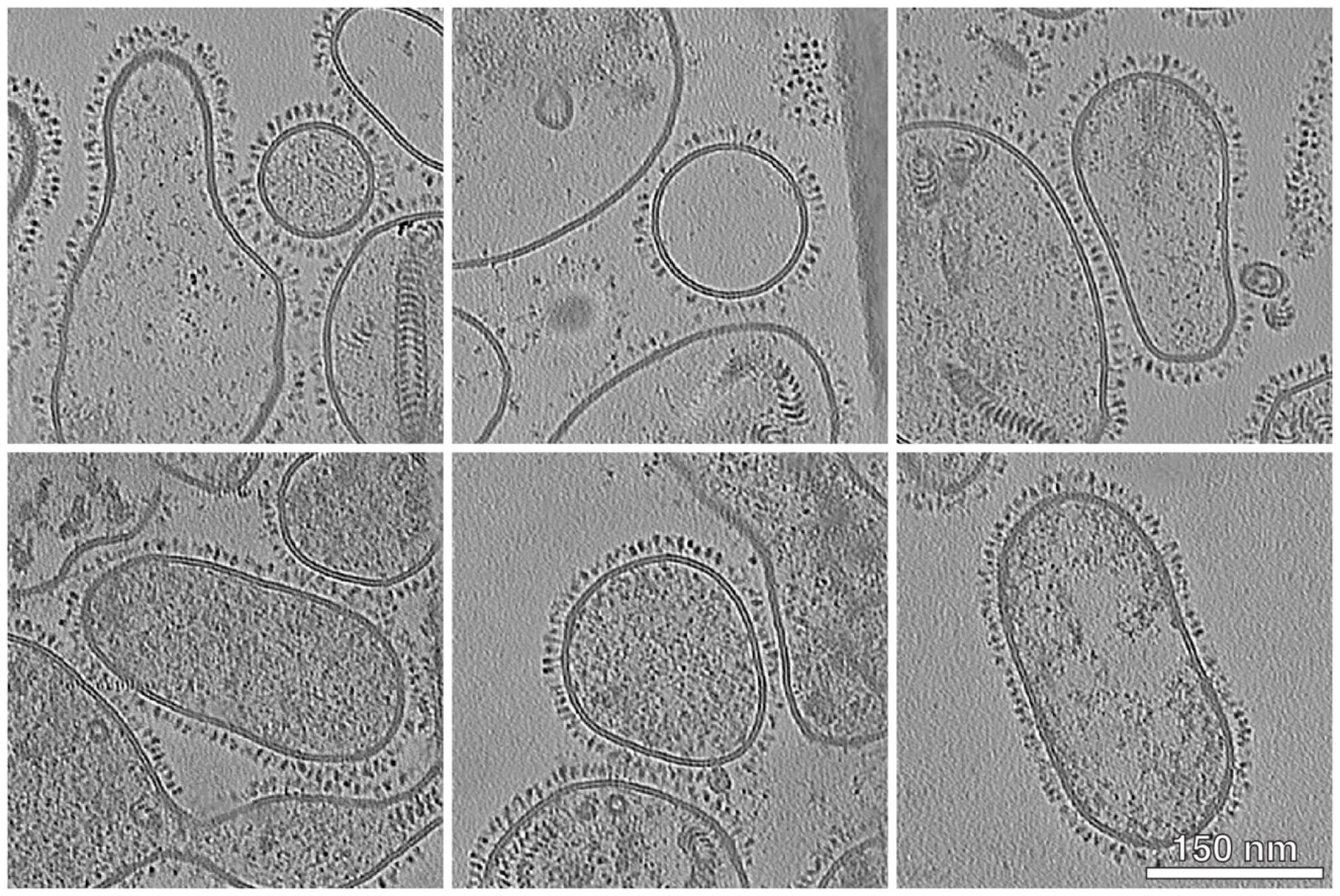
Examples of glycoprotein-coated EVs. EVs have a wide range of sizes, lumenal density, and sometimes lumenal dense phases.

**Supplementary Figure 13:**
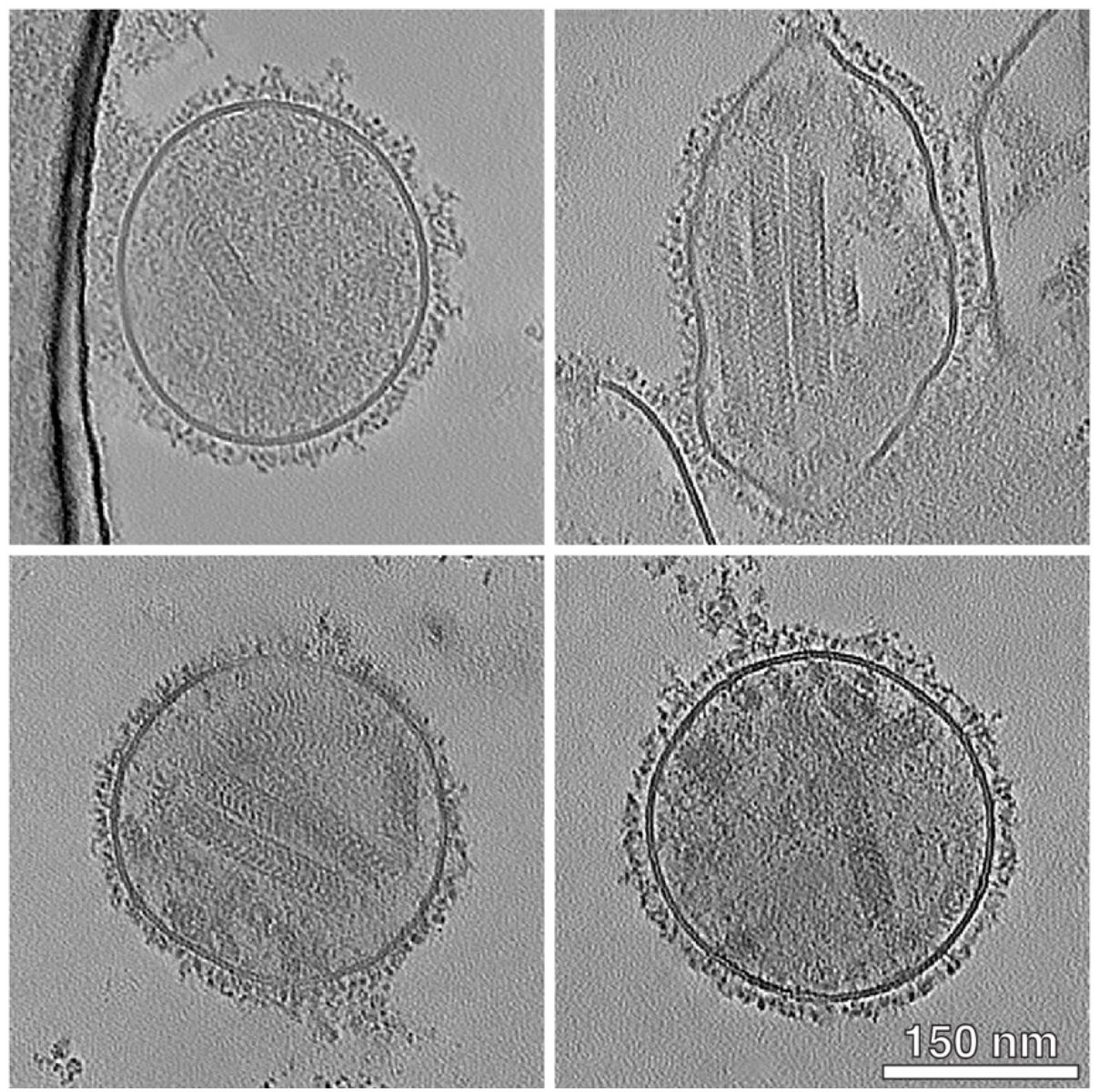
Immunosorbent Cryo-ET of measles virus particles. Like purified virions, immune-adsorbed virions have spherical, oblate, and irregular morphologies. No ordered matrix layers are observed under the membrane envelopes.

## Notes

### Competing Interest Statement

The authors have declared no competing interest.

## References

1. Anderson, R. M. & May, R. M. Directly Transmitted Infections Diseases: Control by Vaccination. Science 215, 1053–1060 (1982).

2. Fu, H., et al. Estimating the basic reproduction number of measles in low-and middle-income settings using 172 seroprevalence studies: A modelling approach. PLOS Global Public Health 6, e0006731 (2026).

3. Griffin, D. E. Measles Virus. in Fields virology. 6th ed. Philadelphia: Lippincott Williams & Wilkins 1042–1069 (2013).

4. Rota, P. A. et al. Measles. Nature Reviews Disease Primers 2, 1–16 (2016).

5. Tatsuo, H., Ono, N., Tanaka, K. & Yanagi, Y. SLAM (CDw150) is a cellular receptor for measles virus. Nature 406, 893–897 (2000).

6. Rocke, Z. & Belyayeva, M. Subacute Sclerosing Panencephalitis. in StatPearls (StatPearls Publishing, Treasure Island (FL), 2023).

7. Perry, M., Gravenor, M. B., Cottrell, S., Moore, C. & Griffiths, L. J. Estimates of vaccine effectiveness against measles and mumps: 14 years follow-up of a large cohort in Wales, UK. Int J Epidemiol 55, dyag083 (2026).

8. Venkatesan, P. UK loses measles elimination status as cases rise. The Lancet Infectious Diseases 26, e215 (2026).

9. Aznar, E. et al. Measles outbreak in an occupational setting: challenges to regain elimination status for Spain, 14 January to 11 April 2026. Eurosurveillance 31, 2600458 (2026).

10. Wilson, S. E. et al. Impact of a large measles outbreak associated with transmission in the Americas and Canada’s loss of measles elimination status: descriptive cohort study. BMJ 395, e101123 (2026).

11. Anderer, S. The US Lost Measles Elimination Status—What Now? JAMA https://doi.org/10.1001/jama.2026.26655 (2026) doi:10.1001/jama.2026.26655.

12. Lamb, R. A. Mononegavirales. in Fields Virology 880–884 (Lippincott Williams & Wilkins, Philadelphia, PA, 2013).

13. Gutsche, I. et al. Near-atomic cryo-EM structure of the helical measles virus nucleocapsid. Science aaa5137 (2015) doi:10.1126/science.aaa5137.

14. Hashiguchi, T. et al. Structures of the prefusion form of measles virus fusion protein in complex with inhibitors. Proceedings of the National Academy of Sciences 115, 2496– 2501 (2018).

15. Zyla, D. S. et al. A neutralizing antibody prevents postfusion transition of measles virus fusion protein. Science 384, eadm8693 (2024).

16. Hashiguchi, T. et al. Crystal structure of measles virus hemagglutinin provides insight into effective vaccines. Proc Natl Acad Sci U S A 104, 19535–19540 (2007).

17. Acciani, M. et al. Human neutralizing antibodies targeting the measles virus hemagglutinin and fusion surface proteins. Cell Host & Microbe 34, 1067–1081.e12 (2026).

18. Norris, M. J. et al. Measles and Nipah virus assembly: Specific lipid binding drives matrix polymerization. Science Advances 8, eabn1440 (2022).

19. Turoňová, B. & Wan, W. Subtomogram Averaging. in Cryo-Electron Tomography: Structural Biology in situ (eds Förster, F. & Briegel, A.) 219–256 (Springer International Publishing, Cham, 2024). doi:10.1007/978-3-031-51171-4_8.

20. Liljeroos, L., Huiskonen, J. T., Ora, A., Susi, P. & Butcher, S. J. Electron cryotomography of measles virus reveals how matrix protein coats the ribonucleocapsid within intact virions. PNAS 108, 18085–18090 (2011).

21. Ke, Z. et al. Promotion of virus assembly and organization by the measles virus matrix protein. Nat Commun 9, 1736 (2018).

22. Battisti, A. J. et al. Structure and assembly of a paramyxovirus matrix protein. Proceedings of the National Academy of Sciences 109, 13996–14000 (2012).

23. Upadhye, V. V. et al. Cryo-electron tomography of Nipah virus structural protein complexes in virus-like particles. 2026.07.16.738223 Preprint at 10.64898/2026.07.16.738223 (2026).

24. Feldmann, H., Sanchez, A. & Geisbert, T. W. Filoviridae: Marburg and Ebola viruses. In Fields virology. 6th ed. Philadelphia: Lippincott Williams & Wilkins 923–56 (2013).

25. Jayakar, H. R., Jeetendra, E. & Whitt, M. A. Rhabdovirus assembly and budding. Virus Research 106, 117–132 (2004).

26. Iwasaki, M. et al. The Matrix Protein of Measles Virus Regulates Viral RNA Synthesis and Assembly by Interacting with the Nucleocapsid Protein. J Virol 83, 10374–10383 (2009).

27. Pohl, C., Duprex, W. P., Krohne, G., Rima, B. K. & Schneider-Schaulies, S. Measles virus M and F proteins associate with detergent-resistant membrane fractions and promote formation of virus-like particles. Journal of General Virology 88, 1243–1250 (2007).

28. Jenni, S. et al. Structure of the Vesicular Stomatitis Virus L Protein in Complex with Its Phosphoprotein Cofactor. Cell Reports 30, 53–60.e5 (2020).

29. Zhou, K. et al. Atomic model of vesicular stomatitis virus and mechanism of assembly. Nat Commun 13, 5980 (2022).

30. Welsch, S. et al. Electron Tomography Reveals the Steps in Filovirus Budding. PLoS Pathog 6, e1000875 (2010).

31. Wan, W. et al. Structure and assembly of the Ebola virus nucleocapsid. Nature 551, 394–397 (2017).

32. Wan, W. et al. Ebola and Marburg virus matrix layers are locally ordered assemblies of VP40 dimers. eLife **9**, e59225 (2020).

33. Brennan, J. W. & Sun, Y. Defective viral genomes: advances in understanding their generation, function, and impact on infection outcomes. mBio 15, e00692–24 (2024).

34. Manzoni, T. B. & López, C. B. Defective (Interfering) Viral Genomes Re-Explored: Impact on Antiviral Immunity and Virus Persistence. Future Virology 13, 493–503 (2018).

35. Xu, J. et al. Replication defective viral genomes exploit a cellular pro-survival mechanism to establish paramyxovirus persistence. Nat Commun 8, 799 (2017).

36. Sidhu, M. S. et al. Defective Measles Virus in Human Subacute Sclerosing Panencephalitis Brain. Virology 202, 631–641 (1994).

37. Shah, P. N. M. et al. Characterization of the rotavirus assembly pathway in situ using cryoelectron tomography. Cell Host Microbe S1931-3128(23)00108–7 (2023) doi:10.1016/j.chom.2023.03.004.

38. Watanabe, R. et al. Intracellular Ebola virus nucleocapsid assembly revealed by *in situ* cryo-electron tomography. Cell 187, 5587–5603 (2024).

39. Vallbracht, M. et al. Nucleocapsid assembly drives Ebola viral factory maturation and dispersion. Cell 188, 704–720.e17 (2025).

40. Ratnayake, D. et al. Pre-assembly of biomolecular condensate seeds drives RSV replication. Nature 652, 189–200 (2026).

41. Rima, B. et al. ICTV Virus Taxonomy Profile: Pneumoviridae. J Gen Virol 98, 2912–2913 (2017).

42. Marcink, T. C., Wang, T., Georges, A. des, Porotto, M. & Moscona, A. Human parainfluenza virus fusion complex glycoproteins imaged in action on authentic viral surfaces. PLOS Pathogens 16, e1008883 (2020).

43. Mastronarde, D. N. Automated electron microscope tomography using robust prediction of specimen movements. Journal of Structural Biology 152, 36–51 (2005).

44. Khavnekar, S., Erdmann, P. S. & Wan, W. TOMOMAN: a software package for large-scale cryo-electron tomography data preprocessing, community data sharing and collaborative computing. J Appl Cryst 57, 2010–2016 (2024).

45. Zheng, S. Q., et al. MotionCor2: anisotropic correction of beam-induced motion for improved cryo-electron microscopy. Nature Methods 14, 331–332 (2017).

46. Grant, T. & Grigorieff, N. Measuring the optimal exposure for single particle cryo-EM using a 2.6 Å reconstruction of rotavirus VP6. eLife Sciences e06980 (2015) doi:10.7554/eLife.06980.

47. Kremer, J. R., Mastronarde, D. N. & McIntosh, J. R. Computer Visualization of Three-Dimensional Image Data Using IMOD. Journal of Structural Biology 116, 71–76 (1996).

48. Khavnekar, S. & Wan, W. An approach for coherent periodogram averaging of tilt-series data for improved contrast transfer function estimation. FEBS Open Bio 15, 1209–1218 (2025).

49. Liu, Y. et al. IsoNet2 determines cellular structures at submolecular resolution without averaging. 2025.12.09.693325 Preprint at 10.64898/2025.12.09.693325 (2025).

50. Turoňová, B., Schur, F. K. M., Wan, W. & Briggs, J. A. G. Efficient 3D-CTF correction for cryo-electron tomography using NovaCTF improves subtomogram averaging resolution to 3.4Å. Journal of Structural Biology 199, 187–195 (2017).

51. Last, M. G., Abendstein, L., Voortman, L. M. & Sharp, T. H. Ais: streamlining segmentation of cryo-electron tomography datasets. eLife 13, (2024).

52. Pettersen, E. F. et al. UCSF Chimera--a visualization system for exploratory research and analysis. J Comput Chem 25, 1605–1612 (2004).

53. Wan, W., Khavnekar, S. & Wagner, J. STOPGAP: an open-source package for template matching, subtomogram alignment and classification. Acta Cryst D 80, 336–349 (2024).

54. Tegunov, D. & Cramer, P. Real-time cryo-electron microscopy data preprocessing with Warp. Nature Methods 16, 1146–1152 (2019).

55. Tegunov, D., Xue, L., Dienemann, C., Cramer, P. & Mahamid, J. Multi-particle cryo-EM refinement with M visualizes ribosome-antibiotic complex at 3.5 Å in cells. Nat Methods 18, 186–193 (2021).

56. Dolinsky, T. J. et al. PDB2PQR: expanding and upgrading automated preparation of biomolecular structures for molecular simulations. Nucleic Acids Res 35, W522–W525 (2007).

57. Jurrus, E. et al. Improvements to the APBS biomolecular solvation software suite. Protein Science 27, 112–128 (2018).

58. Lamm, L. et al. MemBrain v2: an end-to-end tool for the analysis of membranes in cryo-electron tomography. Nat Methods 1–10 (2026) doi:10.1038/s41592-026-03178-8.

