## Supplementary Table 1 for "Molecular Architecture and Pleomorphism of Intact Measles Virus Particles"

|  | UV Inactivated | Glutaraldehyde Inactivated |
| --- | --- | --- |
| Magnification | 64,000× | 64,000× |
| Voltage (kV) | 300 | 300 |
| Electron exposure (-e/ Å^2^) | ~123 | ~123 |
| Defocus range (μm) | -3.5 – -5.0 | -3.0 – -5.0 |
| Detector | Gatan Quantum K3 | Gatan Quantum K3 |
| Slit width (eV) | 10 | 10 |
| Tilt range (min/max, step) | -60º/60º, 3º | -60º/60º, 3º |
| Tilt scheme | Hagen scheme | Hagen scheme |
| Pixel size (Å) | 1.36 | 1.36 |
| Tomograms (used/acquired) | 25 / 38 | 74 / 87 |

**Supplementary Table 1:** Summary of tomographic data collection parameters
