## Supplementary Table 2 for "Molecular Architecture and Pleomorphism of Intact Measles Virus Particles"

|  | Loose NC | Coated NC | NC Coat | Prefusion F | Postfusion F |
| --- | --- | --- | --- | --- | --- |
| Number of Particles | 50,179 | 27.438 | 20,462 | 23,121 | 30,060 |
| Symmetry | C1 | C1 | C2 | C3 | C3 |
| Resolution | 8.1 | 7.4 | 7.1 | 18.1 | 16.1 |

**Supplementary Table 2:** Summary of STA parameters
